# Molecularly targeted fluorescent probes for IDH1-mutant glioma imaging

**DOI:** 10.64898/2026.12.01.770704

**Authors:** Rin Yang, Gourav Kumar, Kyle Milnes, Kai Tao, Gauri Malankar, Stephen Bowden, Linton T. Evans, Scott C. Davis, Melissa H. Wong, Lei G. Wang, Summer L. Gibbs

## Abstract

Low grade gliomas (LGGs) are central nervous system tumors that arise most commonly in young patients, typically in the second to fourth decade of life. Despite LGGs indolent growth and favorable histology, these tumors invariably undergo malignant transformation leading to early mortality if left untreated. LGGs are often managed surgically, where a gross total resection (GTR) can have an enormous impact on a patient’s trajectory, adding decades of life and minimizing neurological morbidities. However, utilizing current intraoperative tools GTR for LGGs is achieved in <15% of patients, where the persistent surgical challenge is a strong white light visualized resemblance of LGG and healthy brain tissue. Fluorescence guided surgery (FGS) offers real-time intraoperative visualization of disease- or tissue-specific fluorescent contrast agents to highlight surgical targets of interest and has the potential to improve tumor resections. Food and Drug Administration (FDA) approved contrast agents, including 5-aminoleuvulenic acid/protoporphyrin-IX (5-ALA/PpIX), sodium fluorescein, and indocyanine green (ICG) have found strong utility in neurosurgery, but largely for high grade disease with minimal utilty for LGG. Herein, a LGG-specific fluorescent contrast agent was developed to improve intraoperative visualization and GTR. LGGs commonly overexpress isocitrate dehydrogenase (IDH) mutations, where inhibitors have been designed and FDA approved for therapeutic utility. The LGG-specific contrast agents developed herein leverage IDH inhibitors labeled with cell membrane permeant OregonFluor probes. These designed FGS contrast agents show molecular specificity in purified proteins, *in vitro* and *in vivo* studies motivating continued development of LGG-specific probes to facilitate FGS to improve GTR of LGGs.

## Introduction

Gliomas are the most common type of primary brain tumors, comprising 30% of central nervous system (CNS) tumors and 80% of all malignant brain tumors.^1^ Isocitrate dehydrogenase (IDH) mutations define major subtypes of adult diffuse glioma and are common in low grade gliomas (LGG) with approximately 80% of diagnosed LGG carrying an IDH mutation.^2^ LGG often arise in young patients, typically in the second to fourth decades of life.^3^ Although not originally malignant, these tumors are characterized by diffuse infiltration and undergo unpredictable malignant transformation to high grade glioma. Patients with low grade tumors often suffer from neurologic morbidity and unless removed completely, these lesions progress to high grade glioma, which is nearly universally fatal.^4^ Notably, unlike high grade tumors, a gross total resection (GTR) of an LGG can have an enormous impact on a patient’s trajectory, adding decades of life and minimizing neurological morbidities, such as tumor-associated seizures.^5-8^ This potential to impact LGG patient’s trajectory is supported by substantial retrospective data which show that the extent of tumor resection is strongly associated with time to progression, malignant transformation, and overall survival (OS) in all subtypes of LGG.^9-13^ Larger postoperative residual tumor volumes are associated with shorter progression-free survival (PFS) and OS in patients with grade II and III gliomas.^14^ Van den Bent *et al* showed that residual tumor volumes as low as 0.1 to 5.0 cc had a significant negative impact on OS.^15^ However, total resection of IDH-mutant gliomas with R0 margins is achieved in <15% of patients, which not only abrogates the benefits of surgery but also increases likelihood of disease recurrence.^16^ This surgical challenge is due to the diffuse infiltrative nature of IDH-mutant gliomas, which results in lack of clear borders that complicate efforts for conservation of normal brain tissue especially in existing workflows using current intraoperative tools.

Current surgical workflows and intraoperative tools demonstrate limitations that contribute to decreased rates of GTR. The widespread adoption of image guidance or stereotaxis has allowed surgeons to navigate throughout the surgery using co-registered pre-operative magnetic resonance imaging (MRI). However, registration accuracy degrades as the surgery progresses, and is at its worst at the end of resection, when it is most needed. Efforts to obtain updated intraoperative images are either extremely resource-intensive (intraoperative MRI) or deploy imaging modalities (ultrasound/CT) for which LLG’s are poorly-visualized. Thus far, these efforts have not established a promising new path to improve LGG GTR.

Fluorescence guided surgery (FGS) offers real-time intraoperative visualization of disease- or tissue-specific fluorescent contrast agents to highlight surgical targets of interest. In neurosurgery, there are currently several Food and Drug Administration (FDA) approved fluorescent contrast agents, including 5-aminoleuvulenic acid/protoporphyrin-IX (5-ALA/PpIX), sodium fluorescein, and indocyanine green (ICG). Prior to approval in the US in 2017, a phase III trial of 5-ALA-PpIX found improved rates of GTR (60% vs 36%) in HGG; however, these favorable metrics have not translated to LGG.^17, 18^ Studies exploring the efficacy of ALA/PpIX report that less than one-third of LGGs exhibit visible fluorescence with ALA/PpIX, and when present, it is typically faint and associated with foci of malignant transformation.^19, 20^ Furthermore, sodium fluorescein or ICG rely on blood brain barrier (BBB) disruption for tumor contrast, which may be limited in nonenhancing LGG.^21, 22^ Thus, none of the approved FGS agents have demonstrative substantial utility to guide the resection of IDH-mutant gliomas. Herein, we aim to develop fluorescent probes specific for IDH-mutant glioma resection to fill this unmet clinical need.

IDH-mutations were discovered to be oncogenic drivers across both solid and liquid tumors in 2009, where they have been leveraged as targets for therapeutic development.^23, 24^ In 2024, Vorasidenib was FDA approved for the treatment of IDH-mutant grade 2 astrocytoma or oligodendroglioma following surgery.^25^ A variety of other IDH-mutant inhibitors have also been developed with different protein binding sites, binding kinetics, and mutational targets. Herein, Crelosidenib (LY3410738), a second-generation IDH-mutant inhibitor was utilized for contrast agent development to enable IDH-targeted contrast during FGS of LGGs.^26^ Clinical trials with oral Crelosidenib have demonstrated notable brain penetrance by the rapid and durable normalization of D-2-hydroxyglutarate levels in IDH-mutant glioma patients.^27^ Notably, Crelosidenib covalently binds to IDH outside the dimer interface. We hypothesized that a fluorescently labeled version of Crelosidenib could be designed and developed to maintain specificity for the IDH-mutant target. To leverage the molecular specificity of Crelosidenib and retain its ability to target the intracellular IDH R132H mutant, we utilized our previously developed water-soluble, cell-membrane permeant OregonFluor (OF) probes.^28^ Through *in silico* modeling, purified protein labeling, live cell imaging and *in vivo* studies, we investigated varied linker strategies and their effect on IDH target specificity, resulting in a lead IDH mutant targeted probe to aid in FGS of LGGs.

## Materials & Methods

### General

All solvents and chemicals were American Chemical Society (ACS) grade, obtained from commercially available sources and used without further purification unless otherwise noted. High performance liquid chromatography (HPLC)-grade solvents were purchased from Fisher Scientific (Pittsburg, PA). Analytical thin layer chromatography (TLC) was performed on silica gel TLC Silica Gel 60 F_254_ plates. Purification was performed on a Biotage Selekt System using pre-packed silica gel cartridges or on a reverse phase preparative HPLC (Agilent 1250 Infinity HPLC, Santa Clara, CA).

### Prep-HPLC purification

Prep-HPLC purification was performed on reverse phase preparative HPLC system (Agilent 1250 Infinity HPLC). The fluid handling unit was equipped with a Preparative C18 column (InfinityLab Poroshell 120 HPH-C18 Column, 21.2 x 150 mm, 4 µm), a dual-wavelength absorbance detector (254 nm, 750 nm), and a manual injector outfitted with a semi-preparative flow cell. Solvent A was water containing 0.1% trifluoroacetic acid and solvent B was acetonitrile containing 0.1% trifluoroacetic acid. The purification utilized a linear gradient from 10-90% solvent B over 50 min at a flow rate of 10 mL/min.

### Structure and purity characterization

The purity of all the compounds was assessed using 1260 infinity HPLC integrated with electrospray ionization (ESI) single quadrupole (SQ) mass spectrometry (Infinity Lab LC/MSD iQ, Agilent). Analyses were completed using a C_18_ column (InfinityLab Poroshell 120 EC-C18, 2.1 x 50 mm, 2.7 µm). The mobile phases were water and acetonitrile, each containing 0.1% of formic acid with a linear gradient set at 0.4 mL/min, and all compounds were identified by mass-to-charge (m/z) ratio. ^1^H nuclear magenetic resonance (NMR) spectra were recorded on a Bruker 400 MHz Avance II+ spectrometer (Bruker, Billerica, MA). MestReNova software (14.3.3-33362) was used for NMR data processing. The samples were dissolved in NMR-grade CD_3_OD-*d*_*4*_, and DMSO-*d*_*6*_ solvents. Chemical shifts (δ) are reported in parts per million (ppm) referenced to the residual solvent resonances (DMSO-*d*_6_: 2.50 ppm for ^1^H NMR; CD_3_OD: 3.31 ppm for ^1^H NMR). Multiplicity of each peak, singlet (s), doublet (d), triplet (t), quartet (q), doublet of doublets (dd), multiplet (m), with integration are reported for ^1^H NMR.

### Molecular modeling and docking

Molecular docking studies were performed to investigate the predicted binding modes of the Crelosidenib-OF550 probes with the mutant isocitrate dehydrogenase 1 protein (IDH1 R132H). The crystal structure of IDH1 R132H (PDB ID: 8HB9) mutant was retrieved from the Protein Data Bank and prepared for the docking studies using the Schrödinger Maestro molecular modeling suite (Schrödinger, New York, NY). Covalent docking was carried out to examine the potential covalent attachment within the allosteric binding pocket of IDH1 R132H mutant. The docking protocol was used to evaluate the orientation of each probe within the binding site, identify the amino acid residues involved in ligand–protein interactions, and assess the proposed covalent attachment to the target protein. Particular attention was given to the interactions responsible for stabilizing the probes within the allosteric pocket and their binding orientations relative to the reactive amino acid residue. These models were used to assess the feasibility of IDH1 mutant specific binding and guide probe synthesis.^29^

### Absorption and fluorescence spectroscopy

Synthesized probes were solubilized in phosphate buffered saline (PBS, pH 7.4) containing 1% dimethyl sulfoxide (DMSO) at a concentration of 2.5 µM. Absorption and fluorescence emission spectra were collected using a SpectraMax M5 spectrometer (Molecular Devices, Sunnyvale, CA). Extinction coefficients for the synthesized probes were calculated using Beer’s Law plots of absorbance versus concentration. Absolute fluorescence quantum yields were measured on an Edinburgh Instruments (Livingston, Scotland, United Kingdom) FS5 spectrofluorometer (V2) equipped with an SC-30 integrating sphere module. Data analyses were carried out using GraphPad Prism (Boston, MA) version 10.2.3.

### IDH1 WT and IDH1 R132H mutant expression plasmids preparation

Expression plasmids encoding human IDH1 wild-type (WT) and IDH1 R132H mutant with a His tag were transformed into NEB 10-beta competent E. coli (C3019, New England Biolabs, Ipswich, MA) for propagation. Competent cells were mixed with plasmid DNA, incubated on ice for 30 min, heat shocked at 42 °C for 30 s, returned to ice for 5 min, and recovered in 950 µL of outgrowth medium for 1 h at 37 °C. Cells were plated on selective agar. Individual colonies were expanded, plasmid DNA was isolated, and the insert sequence was confirmed before protein expression.

### Plasmid protein expression and purification

Sequence verified plasmids were transformed into BL21 E. coli. A single colony was used to prepare an overnight starter culture, which was then used to inoculate 1 L Lysogeny broth (LB) medium containing carbenicillin. LB medium was prepared with 10 g of tryptone, 5 g of yeast extract, and 10 g of sodium chloride per liter. Cultures were grown with shaking at 37 °C for approximately 6 h, induced with Isopropyl β-D-1-thiogalactopyranoside (IPTG), and incubated overnight at 18-20 °C to support soluble protein expression. Cells were collected by centrifugation, and the bacterial pellets were retained for purification.

Bacterial pellets were resuspended in cold lysis buffer containing 50 mM Tris, 300 mM sodium chloride, 10 mM imidazole, and a protease inhibitor at pH 8.0. Cells were lysed by sonication on ice, and the lysate was clarified by centrifugation at 20,000 × g for 1 h at 4 °C. The soluble fraction was passed through a 0.45 µm filter before chromatography. His tagged IDH1 was captured on a Ni-NTA affinity column. The column was washed with lysis buffer containing 20 mM imidazole, and IDH1 was eluted with buffer containing 250 mM imidazole. Fractions containing IDH1 were pooled.

The pooled nickel eluate was desalted to remove imidazole before size exclusion chromatography. The desalted sample was purified on a Superdex column (Cytiva) using a fast protein liquid chromatography (FPLC) system. Fractions corresponding to the IDH1 peak were combined and exchanged into half strength PBS containing 125 mM sucrose. The protein concentration was measured by absorbance at 280 nm before downstream use and storage.

The purified fractions were evaluated by sodium dodecyl sulfate (SDS) polyacrylamide gel elecrophoresis (PAGE) using NuPAGE 4-12% Bis-Tris gels with SDS running buffer (Invitrogen/Thermo Fisher Scientific, Waltham, MA). Samples were prepared with 4X lithium dodecyl sulfate (LDS) sample buffer. Protein purity was assessed from the gel, where the expected IDH1 band was approximately 47 kDa. Protein identity was assessed by immunoblotting using an IDH1 R132H specific antibody (clone EPR26774-1, Abcam, Waltham, MA, ab323320), and a total IDH1 antibody.

### Purified protein probe labeling assay

In a 30 µL reaction, 9 µg of each purified protein was incubated with each probe at 1µM for 30 minutes in the dark at room temperature. NuPAGE 4-12% Bis-Tris gels were loaded identically with each sample, PageRuler Plus Prestained Protein Ladder was loaded in reference lanes. After the dye front reached the bottom of the gel, gels were imaged using an iBright FL1500 imaging system (Thermo Fischer Scientific) in the 555 and 647 nm channels. Gels were either stained with SimplyBlue SafeStain to assess protein loading or transferred to a 0.2 µm PVDF membrane for immunoblotting.

### Cell culture

Human glioma cell lines, U87 cells expressing IDH WT (ATCC; Manassas, Virginia, United States) and the isogenic IDH1 R132H HTB-14IG mutant (ATCC), were cultured in DMEM + 10% fetal bovine serum (FBS) + 1x Penicillin Streptomycin. Cells were maintained at 37 °C and 5% CO_2_ and all experiments were conducted when cells were at 70-80% confluence.

### Live cell fluorescence imaging

For all *in vitro* studies, cells were seeded in 8-well chamber plates at a seeding density of 20,000 cells/well and grown for 48 h before staining experiments. Culture medium was removed and cells were gently washed with Fluorobrite. Cells were incubated with the synthesized probes at 1 µM concentration for 30 min at 37 °C. Hoechst 33342 (1 µg/mL) was used for nuclear staining and Wheat Germ Agglutinin (WGA)-AF488 (1 µg/mL) was used for membrane visualization. Imaging was completed using a Zeiss Apotome 3 microscope with an Axio Observer (Zeiss, Oberkochen, Germany). All images were collected at 40x magnification. Images were analyzed using a custom Python-based image-processing pipeline. Individual cells and nuclei were identified using the Mesmer deep-learning segmentation algorithm (DeepCell), using nuclear and membrane staining channels to generate whole-cell and nuclear segmentation masks, respectively on the raw images. Cytoplasmic masks were generated by excluding nuclear regions from the corresponding whole-cell masks and the mean fluorescence intensity per pixel per cell was averaged from this region for quantitative analysis.

### Animal models

All animal studies were approved by the Institutional Animal Care and Use Committee (IACUC) at Oregon Health and Science University (OHSU). All mice were housed and treated in accordance with an IACUC-approved protocol. Mixed male and female (50/50) athymic nude mice (Charles River; Wilmington, MA) at 6-8 weeks of age were used for these studies. HTB-14IG cells were grown to 70-80% confluence and implanted at a concentration of 1×10^6^ cells/100 µL PBS. Athymic nude mice were anesthetized using 2% isoflurane. A 25-gauge needle was used to implant HTB-14IG cells subcutaneously in bilateral flanks. The tumors were grown to a maximum size of 750 mm^3^ and monitored for ulceration.

### *In vivo* probe administration

Nude mice were fed a chlorophyll-free diet (Animal Specialties, Quakertown, PA) for 7 days prior to imaging studies. Tumor-bearing nude mice were injected with synthesized Crelosidenib-OF550(3) formulated in co-solvent (Kolliphor ethylene oxide (EL) and serum) at a dose of 2.5 mg/kg intravenously in the lateral tail vein 4-hours before imaging, where dose and image timing were selected based on previous studies with fluorophore labeled small molecule inhibitors.^28, 30^ Additionally, Hoechst 33342 was injected at 10 mg/kg in PBS 2 h before takedown. Mice were humanely euthanized by carbon dioxide inhalation followed by cervical dislocation, which is consistent with the American Veterinary Medical Associated Guidelines. Tissues including tumor, muscle, and internal organs were resected and imaged, where tumors were also bisected and further imaged to observe intratumoral distribution of fluorescence.

### *In vivo* imaging and quantification

All images were collected using a custom-built, small animal imaging system capable of color and fluorescence imaging. Briefly, the imaging system consists of a QImaging EXi Blue monochrome camera (Surrey, British Columbia, Canada) for fluorescence detection with a removable Bayer filter permitting the collection of co-registered color and fluorescence images. Imaging of the synthesized Crelosidenib-OF550(3) probe *in vivo* was completed with excitation using a 555 ± 28 nm LED from a Lumencor SPECTRA light engine (Beaverton, OR) and signal detection with a 605 ± 30 nm bandpass emission filter (Chroma Technologies, Bellows Falls, VT). Tissue fluorescence intensities were quantified using custom-written MATLAB (Natick, MA) code permitting region of interest (ROI) selection (tumor and muscle) on the white light images but blinded to the co-registered fluorescence image. Average fluorescence intensities were normalized to exposure time, and these values were used to calculate tissue signal intensities permitting quantification of tumor-to-muscle (T/M) signal-to-background-ratios (SBR).

### Statistical Analysis

All statistical analysis were performed using GraphPad Prism (Version 11). A Welsch’s t-test was used between two independent groups without assuming for equal variance or sample sizes. One-way analysis of variance (ANOVA) was used for comparisons between multiple groups with Tukey’s post-hoc analysis to note significant comparisons between groups.

## Results

### Molecular Docking Analysis

A PEG_10_ linker was evaluated to determine if it was of suffient length to covalently attach a fluorophore without disrupting the IDH inhibitor Crelosidenib protein binding. Crelosidenib was docked into the allosteric pocket of the IDH1 R132H mutant (PDB ID: 8HB9) using Schrödinger Maestro resulting in a docking score of -12.6, where the pose reproduced the expected binding mode (**Figure 1a**). Crelosidenib was anchored by a covalent bond to Cys269A. The carbonyl oxygen of the piperazine amide accepted hydrogen bonds from the backbone amine groups of Asn271 and His132. At the other end of the molecule, the aminopyrimidine core formed two hydrogen bonds with the backbone of Ile128. The exocyclic amine donated to the Ile128 carbonyl, and a pyrimidine nitrogen accepted from the Ile128 amide. The oxazinone carbonyl accepted a hydrogen bond from the backbone amine of Leu120, and the bicyclic ring system was further stabilized by π-π stacking with Trp124. The remainder of the molecule sat in a largely hydrophobic environment lined by Ile251, Val255, Ala258, Met259, Trp267, Pro127, Ile129, Ile130, Val281, Ala282 and Met291, which accommodated the cyclopropyl, phenyl and piperazine groups.

**Figure 1.**
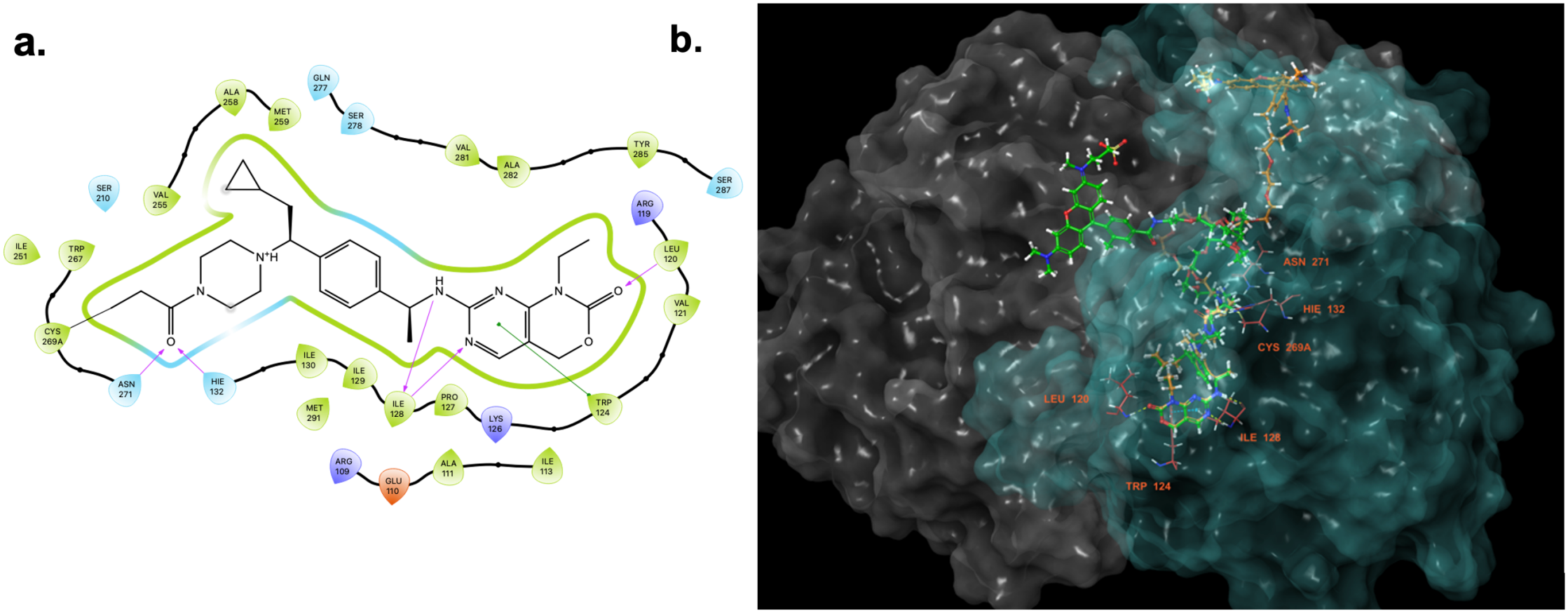
Molecular docking of Crelosidenib and the proposed Crel-OF550 probes. a) Two-dimensional interaction diagram shows the binding interactions of Crelosidenib within the IDH1 R132H mutant binding pocket. b) Three-dimensional representation of the binding poses of **Crel-OF550(2)** (golden) and **Crel-OF550(3)** (green) within the binding pocket, illustrating their respective binding orientations and interactions with the surrounding amino acid residues

The two Crelosidenib labeled probes, **Crel-OF550(2)** and **Crel-OF550(3)**, were docked into the same pocket. In both cases the Crelosidenib portion adopted the same pose and kept the same set of interactions as the parent inhibitor, including the covalent linkage to Cys269, the hydrogen bonds with Asn271, His132, Ile128 and Leu120, and the π-π stacking with Trp124. The PEG_10_ linker left the pocket and extended towards the protein surface, so the OF550 fluorophore label sat in the solvent without steric hinderance with the protein (**Figure 1b**). The docking scores were -10.06 for **Crel-OF550(2)** and -13.42 for **Crel-OF550(3)**, compared with -12.6 for the Crelosidenib parent molecule. These docking scores were used to evaluate binding feasibility, but were not expected to predict quantitative affinity. Taken together, the results showed that a PEG_10_ spacer was of sufficient length to carry the fluorophore label outside of the inhibitor binding pocket, enabling similar Crelosidenib binding between the parent drug and the fluorophore labeled probes, supporting synthetic development.

### Synthesis of Crel-OF550 Probes

The molecular docking model suggested that a PEG_10_ linker was of sufficient length for labeled Crelosidenib to occupy the allosteric pocket of mutant IDH1, with a fluorophore extending out into solvent on the protein surface, and the entire probe covalently bound to the protein. Synthesis began with commercially available precursor **1**, which was coupled with 4-bromobut-2-enoic acid after activation with oxalyl chloride. This gave amide **2** as a mixed allylic bromide/chloride, the result of partial halide exchange during acid chloride formation. The allylic halide served as an electrophilic handle for the next step. Compound **2** was then alkylated with a Boc-protected PEG_10_ amine under Finkelstein-type conditions (KI, K_2_CO_2_), giving the PEGylated (*E*)-but-2-enamides (**3,5**). Removal of the Boc group with HCl in isopropanol gave the free amines (**4,6**), which were used directly in the next step. Finally, PyBOP- and DIPEA-mediated amide coupling of amines (**4,6**) with OF550-COOH gave the final probes **Crel-OF550(2)** and **Crel-OF550(3)** (**Figure 2a, 2b**). Synthetic details and characterization are provided in the supplement (**Figure S1-S7**). The flexible PEG_10_ linker connected the OF550 fluorophore to the inhibitor, enabling optical imaging for further biological evaluation.

**Figure 2.**
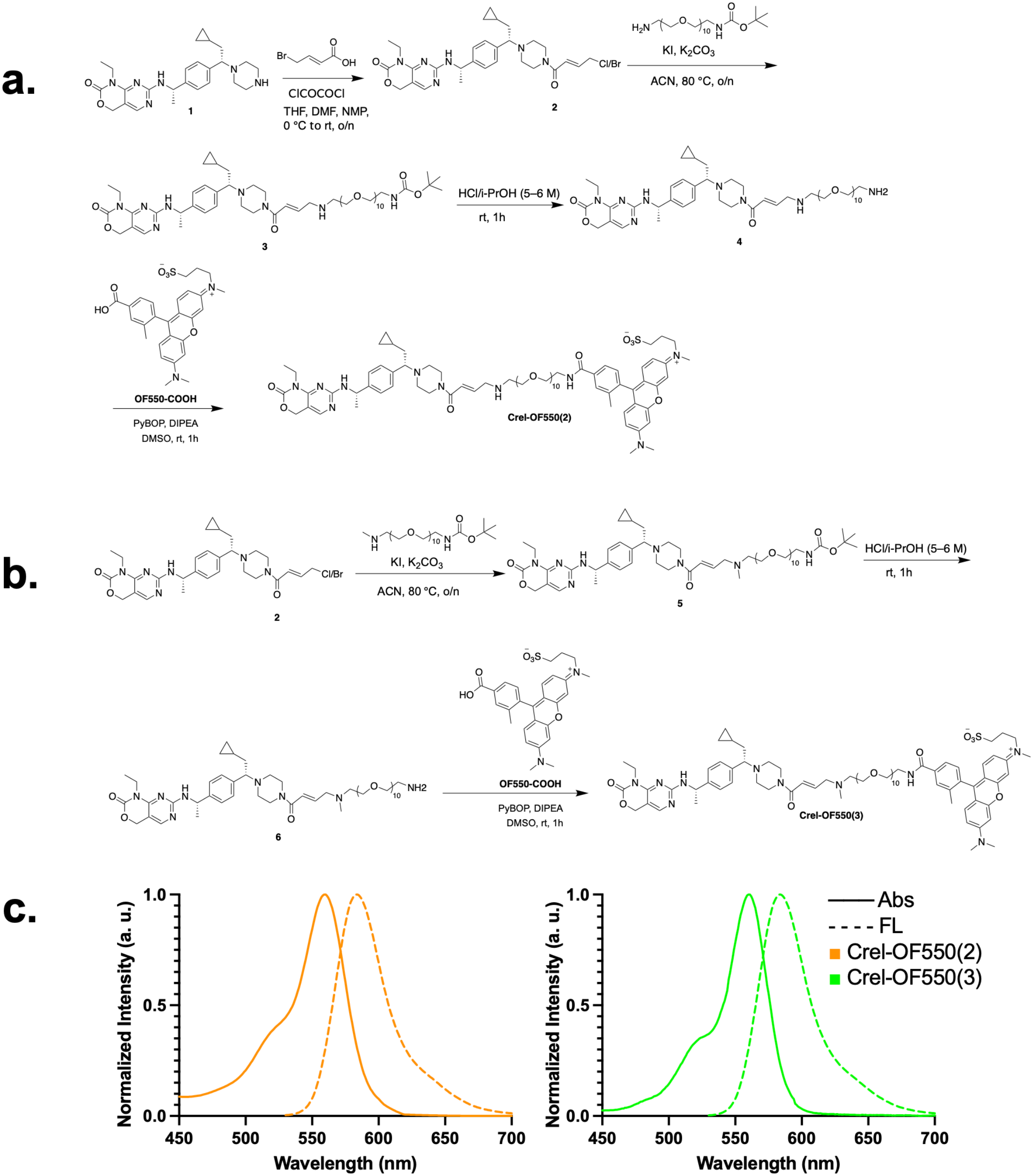
Synthesis and photophysical characterization of Crel-OF550 probes. a) Synthetic scheme for the preparation of **Crel-OF550(2)**. b) Synthetic scheme for the preparation of **Crel-OF550(3)**. c) Photophysical characterization of both probes in phosphate-buffered saline (PBS, pH 7.4) at a concentration of 2.5 µM in the presence of 1% dimethyl sulfoxide (DMSO).

### Photophysical Property Characterization

The photophysical properties of the two **Crelosidenib-OF550** probes were characterized in phosphate-buffered saline (PBS) to evaluate their optical behavior under physiologically relevant aqueous conditions (**Figure 2c, Table 1**). Both probes exhibited an absorption maximum at 560 nm with emission maxima of 584 and 586 nm, respectively. These values corresponded to Stokes shifts of 24 and 26 nm, providing sufficient separation between excitation and emission wavelengths for fluorescence detection using standard filter sets. The molar extinction coefficients were determined to be 6.17 × 10^4^ M^−1^ cm^−1^ for **Crel-OF550(2)** and 5.09 × 10^4^ M^−1^ cm^−1^ for **Crel-OF550(3)**, indicating favorable absorption characteristics at their respective absorption maxima. The absolute fluorescence quantum yields were 35.3% and 31.4%, respectively. Based on these values, the calculated molecular brightness (ε × Φ) was 2.18 × 10^4^ M^−1^ cm^−1^ for **Crel-OF550(2)** and 1.59 × 10^4^ M^−1^ cm^−1^ for **Crel-OF550(3)**. Overall, both probes displayed comparable photophysical properties in aqueous buffer, with **Crel-OF550(2)** exhibiting a modestly higher extinction coefficient, quantum yield, and overall brightness. Taken together, these photophysical characteristics established the suitability of both probes for subsequent evaluation under biologically relevant conditions.

**Table 1.** Tabulated photophysical properties of the **Crel-OF550** Probes*.

| **Compound** | **Molecular weight (g/mol)** | **l<sub>abs</sub> (nm)** | **l<sub>em</sub> (nm)** | **Stokes Shift (nm)** | **ε<br>(M<sup>-1</sup>cm<sup>-1</sup>)** | **Quantum Yield<br>(%)** | **Brightness (M<sup>-1</sup>cm<sup>-1</sup>)** |
|---|---|---|---|---|---|---|---|
| **Crel-OF550(2)** | 1507.8 | 560 | 584 | 24 | 61,700 | 35.3 | 21,780 |
| **Crel-OF550(3)** | 1521.9 | 560 | 586 | 26 | 50,900 | 31.4 | 15,983 |

\*Absorption and emission spectra were collected at 2.5 µM in PBS (7.4 pH) containing 1% DMSO.

### Crelosidenib-OF550 probes preferentially label IDH1 R132H Mutant

The synthesized Crel-OF550 probe candidates were evaluated for binding to purified protein. WT or R132H-mutated IDH protein was synthesized, isolated, purified, and validated by Western blot (**Figure S8**). Each protein was incubated with the Crelosidenib probe candidates, **Crel-OF550(2)** or **Crel-OF550(3)**, and separated using polyacrylamide gel electrophoresis (PAGE) before fluorescence imaging. The gel was then stained with Coomassie blue to assess comparable protein loading.

The resulting image and following quantification revealed that both Crelosidenib probe candidates showed specificity for the R132H mutant IDH protein compared to the WT IDH protein (**Figure 3a, 3b**). Notably, **Crel-OF550(2)** exhibited promiscuous binding to the WT IDH protein, with significantly higher mean fluorescence intensity (MFI) compared to **Crel-OF550(3)** (**Figure 3b**). Direct comparison of the MFI ratios of the IDH mutant versus WT IDH showed a significantly higher signal ratio from **Crel-OF550(3)** (**Figure 3c**). Additionally, the parent fluorophore OF550 alone had no detectable labeling of either WT or mutant-IDH (**Figure 3a**)

**Figure 3.**
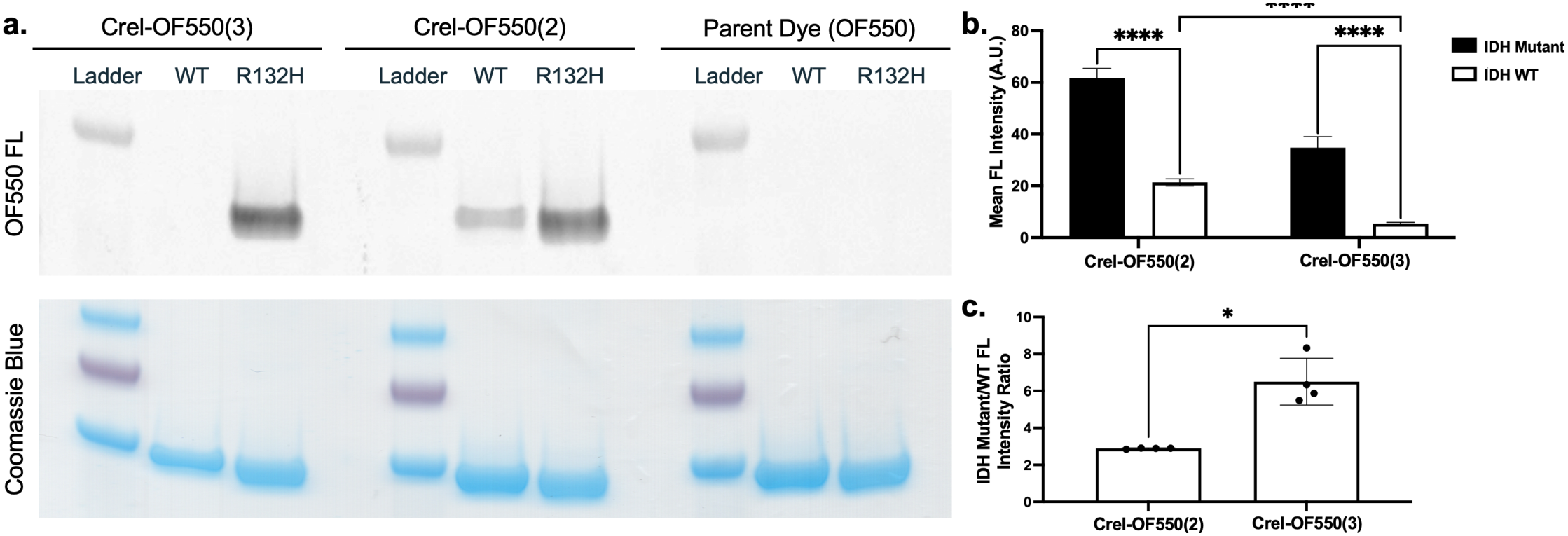
Crelosidenib-OF550 probe molecular specificity on purified protein. a) Fluorescence signal from Crelosidenib probes incubated with purified WT or mutant IDH protein after PAGE separation. Both **Crel-OF550(2)** and **Crel-OF550(3)** showed fluorescence signal from the probes bound to the mutant IDH protein (R132H). **Crel-OF550(2)** showed notable promiscuous binding to the WT IDH protein whereas **Crel-OF550(3)** had minimal detectable signal when incubated with WT IDH. b) Quantification of the fluorescent bands showed significantly higher fluorescence signal for both **Crel-OF550(2)** and **Crel-OF550(3)** binding to the IDH mutant protein versus the WT IDH protein. A significantly higher mean fluorescence intensity (MFI) was observed from **Crel-OF550(2)** binding to WT IDH versus **Crel-OF550(3)**. c) IDH mutant MFI-to-WT IDH MFI signal ratio showed a significantly higher fluorescence intensity ratio for **Crel-OF550(3)** compared to **Crel-OF550(2)**. (* = p < 0.05; **** = p < 0.0005).

Assessment of the probe candidates, **Crel-OF550(2)** and **Crel-OF550(3)**, at this molecular level of complexity confirmed the modeling findings (**Figure 1)** and was able to demonstrate that the therapeutic specificity of this inhibitor translates to visual specificity even after conjugation with the OF550 fluorophore. It also revealed nuances in probe behavior with increased target and background-target signal intensity when Crelosidenib was conjugated to OF550 with a linker containing a secondary amine, **Crel-OF550(2)**. Notably, higher specificity for mutant IDH was observed with our probe that used a linker containing a tertiary amine, **Crel-OF550(3)**.

### *In vitro* staining displays visual specificity with Crel-OF550(3)

**Crel-OF550(2)** and **Crel-OF550(3)** were further evaluated for specificity in live cell staining studies in a human IDH WT glioma cell line, U87, and its IDH mutant derivative cell line, HTB-14IG. IDH expression was validated in the selected cell lines using confirmatory antibody staining (**Figure S9**). To visualize cell membranes and nuclear boundaries, wheat-germ-aggluttinin (WGA) and Hoechst 33342 were used as co-stains, respectively. The U87 IDH WT cell line only stained for IDH WT with an intracellular distribution and HTB-14IG stained for both IDH WT and IDH mutant proteins using immunofluorescence with a similar staining pattern to U87. This was expected as the mutant IDH presents as a heterodimer in cancer because homodimer mutant IDH has been shown to be lethal (**Figure S9**).^2^ Staining of U87 and HTB-14IG cells with the **Crel-OF550(2)** and **Crel-OF550(3)** probe candidates, showed distinct staining pattern differences. **Crel-OF550(2)** showed similar staining patterns in both the IDH WT and IDH mutant cell lines. Comparison of normalized fluorescence intensity across the unstained, **Crel-OF550(2)** and **Crel-OF550(3)** demonstrated strong fluorescence in the IDH mutant HTB-14IG cell line stained with **Crel-OF550(3)** compared to all other staining conditions (**Figure 4a**). Single cell quantification of unstained cells showed no fluroescence difference between the WT IDH U87 cell line and the IDH mutant HTB-14IG cell line. Similarly, minimal specifcity was seen using **Crel-OF550(2)**, where no significant difference was seen between the two stained cell lines. Notably, a statistically significant fluorescence intensity difference was only seen between the IDH WT U87 cells and the IDH mutant HTB-14IG cells using **Crel-OF550(3)** staining (**Figure 4b**).

**Figure 4.**
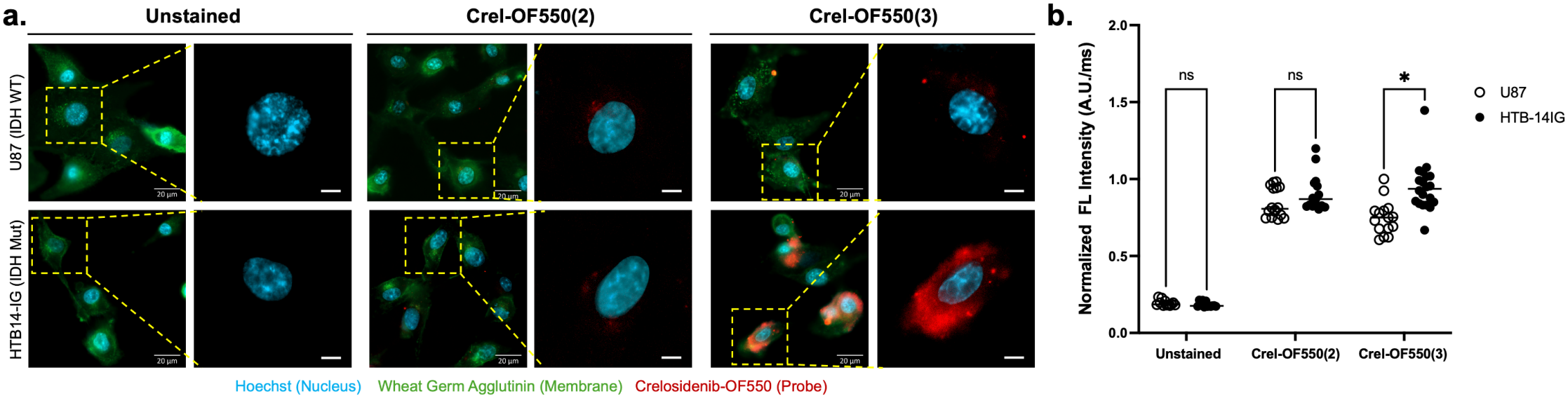
Crelosidenib-OF550 probe in vitro specificity. a) Representative *in vitro* staining of IDH-WT U87 cells and IDH mutant HTB-14IG cells using **Crel-OF550(2)** and **Crel-OF550(3)** (red) with WGA (green) and Hoescht (blue) counterstains. b) Quantification of fluorescence intensity normalized to exposure time of U87 and HTB-14IG cells unstained and stained with either **Crel-OF550(2)** or **Crel-OF550(3)**. (* = p < 0.05. Scale bar = 5 µm).

### Crelosidenib-OF500(3) demonstrated *in vivo* specificity

With only **Crel-OF550(3)** demonstrating *in vitro* specificity, it was selected for specificity testing *in vivo* using xenografted IDH mutant tumors in murine models. Athymic nude mice were subcutaneously implanted with the IDH mutant cell line, HTB-14IG. When tumors reached maximum 750 mm^3^, mice were systemically administered **Crel-OF550(3)** intravenously. Two hours after probe administration, Hoechst 33342 was injected for downstream analyses. Mice were humanely euthanized 4 hours after **Crel-OF550(3)** probe injection and 2 hours after Hoechst injection. White light and fluorescence images of resected, bisected tumors and corresponding gluteus maximus muscle were acquired and quantified for tissue-specific fluorescence intensity (**Figure 5a**).

**Figure 5.**
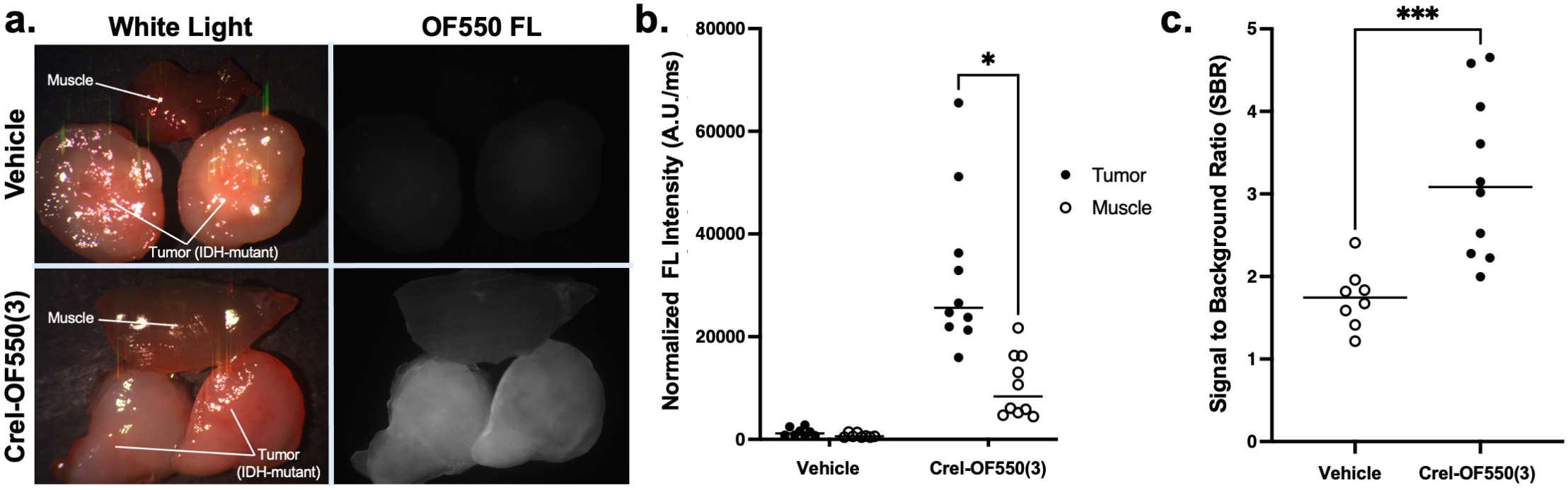
Crel-OF550(3) in vivo specificity. a) Representative white light (left) and fluorescence (right) images of resected subcutaneously implanted IDH mutant HTB-14IG tumors in nude mice compared to surrounding resected muscle tissue. Vehicle injected mice showed minimal fluorescence (top) compared to **Crel-OF550(3)** injected mice (bottom). b) Quantification of tissue-specific fluorescence intensities in muscle and tumor tissue showed minimal difference in autofluorescence in the vehicle injected group. A statistically significant difference in tumor versus muscle fluorescence was seen in the **Crel-OF550(3)** injected mice. c) Tissue specific fluorescence intensities were used to calculate tumor-to-muscle signal to background ratio (SBR), which showed significantly higher signal in the **Crel-OF550(3)** injected mice versus the vehicle injected mice.

Compared to resected tumors from vehicle injected mice, tumors from mice injected with **Crel-OF550(3)** exhibit higher normalized fluorescence intensity. The fluorescence signal from tumors of mice injected with **Crel-OF550(3)** was also higher than that from the corresponding background muscle from the same animals (**Figure 5a**) as well as that from the vehicle injected control animal. Tissue-specific fluorescence quantification showed minimal tumor or muscle autofluorescence and a statistically significant difference between the tumor fluorescence and the muscle fluorescence in the **Crel-OF550(3)** injected animals (**Figure 5b**). Furthermore, the overall signal-to-background (i.e. tumor-to-muscle) ratio was significantly higher in the **Crel-OF550(3)** injected animals compared to the vehicle injected animals (**Figure 5c**). On qualitative observation, bisected tumors showed relatively uniform signal throughout the tumor tissue, and there was minimal accumulation in other organs (**Figure S10**).

## Discussion

In the current clinical landscape, there is a need for contrast agents for real-time guidance of IDH-mutant glioma resection, where complete surgical resection could substantially improve survival for patients. This study explores the utility of an IDH mutatnt inhibitor conjugated to a fluorophore as a potential IDH mutant-specific contrast agent that could be used for fluorescence guide surgical resection of LGGs. The basic probe design was based on a covalent mutant IDH inhibitor, Crelosidenib, conjugated to a cell permeant fluorophore, OregonFluor550 (OF550). Two variations of a PEG_10_ linker were used to facilitate sufficient space between the inhibitor and the fluorophore to preserve the binding mode of the parent inhibitor. A PEG_10_ linker with a secondary amine-group was synthesized, resulting in Crelosidenib-OF550(2) (**Crel-OF550(2)**) and a PEG_10_ linker with a tertiary amine-group was synthesized, resulting in Crelosidenb-OF550(3) (**Crel-OF550(3)**). Molecular docking studies showed similar protein binding modes between the two probes (**Figure 1**). Photophysical properties were also similar between **Crel-OF550(2)** and **Crel-OF550(3)** (**Figure 2**). The IDH mutatnt (i.e., R132H) specificity of the two candidate probes was evaluated in biological systems of increasing complexity. Molecular specificity using purified IDH WT and IDH mutant proteins showed IDH mutant specific signal from both probes, with some IDH WT promiscuity for **Crel-OF550(2)** (**Figure 3**).

This difference in IDH mutant specificity was further highlighted through *in vitro* staining studies using IDH WT U87 cells and IDH mutant HTB-14IG cells. The highest fluorescence intensity was seen in the IDH mutant HTB-14IG cells following staining with **Crel-OF550(3)** compared to staining of the IDH WT U87 cells. Fluorescence intensity was also higher using **Crel-OF550(3)** versus **Crel-OF550(2)** in either cell type, demonstrating improved specificity using **Crel-OF550(3)** compared to **Crel-OF550(2)** (**Figure 4**). To further quantify potential utility for *in vivo* imaging, **Crel-OF550(3)** was tested for tumor contrast in IDH mutant HTB-14IG cells subcutaneously xenografted into nude mice. Tumor to muscle SBR was higher in the **Crel-OF550(3)** injected mice compared to vehicle injected control mice that showed minimal autofluorescence in both the resected tumor and the surrounding muscle tissue (**Figure 5**).

Our modeling studies and calculated docking scores showed the retention of the binding mode between the parent drug and the two drug-fluorophore conjugates. Observations in biological systems of increasing complexity revealed that **Crel-OF550(3)** exhibited superior specificity for the IDH mutant protein in purified protein, *in vitro* and *in vivo* studies. While **Crel-OF550(2)** overall contributed to increased or comparable on-target signal in purified protein and cell staining studies, this probe consistently had increased signal in WT IDH purified protein and cell staining studies compared to its tertiary amine counterpart. These studies emphasize the importance of probe design for specific clinical use cases and that even small molecular changes can result in vastly different biological specificity.

A limitation of the current study is the lack of an orthotopic model that recapitulates clinical conditions, including an intact blood brain barrier. Though Crelosidenib demonstrated appreciable brain penetrance in pre-clinical trials, this characteristic cannot be readily extrapolated to its drug-fluorophore conjugate. Interestingly, when we investigated the normalized fluorescence intensity in healthy brains of probe injected versus vehicle injected mice, we found that the probe injected mouse brains exhibited fluorescence above the level of tissue autofluorescence observed in the brain of vehicle injected mice but this signal was much less than that of the subcutaneous IDH mutant tumor, likely due to lack of the IDH mutant target in the normal brain tissue. Based on these observations, we hypothesize that there is some blood brain barrier penetrance from the lead **Crel-OF550(3)** probe. Future studies will explore the preclinical application of this probe in an orthotopic glioma model with an intact BBB to guide further development. This probe design strategy and manipulation of chemical groups offer a potential neurosurgical solution and fills the unmet clinical need to improve surgical treatment for IDH-mutated gliomas by increasing confidence in gross total resection and reducing recurrence rates.

## Notes

### Competing Interest Statement

The authors have declared no competing interest.

### Funding

- OHSU Knight Cancer Institute

## References

1. Goodenberger ML, Jenkins RB. Genetics of adult glioma. Cancer Genet. 2012;205(12):613–21. Epub 20121211. doi: 10.1016/j.cancergen.2012.10.009. PubMed PMID: 23238284.

2. Han S, Liu Y, Cai SJ, Qian M, Ding J, Larion M, Gilbert MR, Yang C. IDH mutation in glioma: molecular mechanisms and potential therapeutic targets. Br J Cancer. 2020;122(11):1580–9. Epub 20200415. doi: 10.1038/s41416-020-0814-x. PubMed PMID: 32291392; PMCID: PMC7250901.

3. Sanai N, Chang S, Berger MS. Low-grade gliomas in adults. J Neurosurg. 2011;115(5):948–65. doi: 10.3171/2011.7.JNS101238. PubMed PMID: 22043865.

4. Louis DN, Perry A, Reifenberger G, von Deimling A, Figarella-Branger D, Cavenee WK, Ohgaki H, Wiestler OD, Kleihues P, Ellison DW. The 2016 World Health Organization Classification of Tumors of the Central Nervous System: a summary. Acta Neuropathol. 2016;131(6):803–20. Epub 20160509. doi: 10.1007/s00401-016-1545-1. PubMed PMID: 27157931.

5. Chang EF, Smith JS, Chang SM, Lamborn KR, Prados MD, Butowski N, Barbaro NM, Parsa AT, Berger MS, McDermott MM. Preoperative prognostic classification system for hemispheric low-grade gliomas in adults. J Neurosurg. 2008;109(5):817–24. doi: 10.3171/JNS/2008/109/11/0817. PubMed PMID: 18976070.

6. Jakola AS, Myrmel KS, Kloster R, Torp SH, Lindal S, Unsgard G, Solheim O. Comparison of a strategy favoring early surgical resection vs a strategy favoring watchful waiting in low-grade gliomas. JAMA. 2012;308(18):1881–8. doi: 10.1001/jama.2012.12807. PubMed PMID: 23099483.

7. Sepulveda-Sanchez JM, Munoz Langa J, Arraez MA, Fuster J, Hernandez Lain A, Reynes G, Rodriguez Gonzalez V, Vicente E, Vidal Denis M, Gallego O. SEOM clinical guideline of diagnosis and management of low-grade glioma (2017). Clin Transl Oncol. 2018;20(1):3–15. Epub 20171109. doi: 10.1007/s12094-017-1790-3. PubMed PMID: 29124520; PMCID: PMC5785601.

8. Weller M, van den Bent M, Tonn JC, Stupp R, Preusser M, Cohen-Jonathan-Moyal E, Henriksson R, Le Rhun E, Balana C, Chinot O, Bendszus M, Reijneveld JC, Dhermain F, French P, Marosi C, Watts C, Oberg I, Pilkington G, Baumert BG, Taphoorn MJB, Hegi M, Westphal M, Reifenberger G, Soffietti R, Wick W, European Association for Neuro-Oncology Task Force on G. European Association for Neuro-Oncology (EANO) guideline on the diagnosis and treatment of adult astrocytic and oligodendroglial gliomas. Lancet Oncol. 2017;18(6):e315–e29. Epub 20170505. doi: 10.1016/S1470-2045(17)30194-8. PubMed PMID: 28483413.

9. Claus EB, Horlacher A, Hsu L, Schwartz RB, Dello-Iacono D, Talos F, Jolesz FA, Black PM. Survival rates in patients with low-grade glioma after intraoperative magnetic resonance image guidance. Cancer. 2005;103(6):1227–33. doi: 10.1002/cncr.20867. PubMed PMID: 15690327.

10. Ius T, Isola M, Budai R, Pauletto G, Tomasino B, Fadiga L, Skrap M. Low-grade glioma surgery in eloquent areas: volumetric analysis of extent of resection and its impact on overall survival. A single-institution experience in 190 patients: clinical article. J Neurosurg. 2012;117(6):1039–52. Epub 20121005. doi: 10.3171/2012.8.JNS12393. PubMed PMID: 23039150.

11. Skrap M, Mondani M, Tomasino B, Weis L, Budai R, Pauletto G, Eleopra R, Fadiga L, Ius T. Surgery of insular nonenhancing gliomas: volumetric analysis of tumoral resection, clinical outcome, and survival in a consecutive series of 66 cases. Neurosurgery. 2012;70(5):1081–93; discussion 93–4. doi: 10.1227/NEU.0b013e31823f5be5. PubMed PMID: 22067417.

12. Smith JS, Chang EF, Lamborn KR, Chang SM, Prados MD, Cha S, Tihan T, Vandenberg S, McDermott MW, Berger MS. Role of extent of resection in the long-term outcome of low-grade hemispheric gliomas. J Clin Oncol. 2008;26(8):1338–45. doi: 10.1200/JCO.2007.13.9337. PubMed PMID: 18323558.

13. van Veelen ML, Avezaat CJ, Kros JM, van Putten W, Vecht C. Supratentorial low grade astrocytoma: prognostic factors, dedifferentiation, and the issue of early versus late surgery. J Neurol Neurosurg Psychiatry. 1998;64(5):581–7. doi: 10.1136/jnnp.64.5.581. PubMed PMID: 9598670; PMCID: PMC2170094.

14. Katzendobler S, Niedermeyer S, Blobner J, Trumm C, Harter PN, von Baumgarten L, Stoecklein VM, Tonn JC, Weller M, Thon N, Weller J. Determinants of long-term survival in patients with IDH-mutant gliomas. J Neurooncol. 2024;170(3):655–64. Epub 20240924. doi: 10.1007/s11060-024-04826-9. PubMed PMID: 39316316; PMCID: PMC11614945.

15. Wijnenga MMJ, French PJ, Dubbink HJ, Dinjens WNM, Atmodimedjo PN, Kros JM, Smits M, Gahrmann R, Rutten GJ, Verheul JB, Fleischeuer R, Dirven CMF, Vincent A, van den Bent MJ. The impact of surgery in molecularly defined low-grade glioma: an integrated clinical, radiological, and molecular analysis. Neuro Oncol. 2018;20(1):103–12. doi: 10.1093/neuonc/nox176. PubMed PMID: 29016833; PMCID: PMC5761503.

16. Schomas DA, Laack NN, Rao RD, Meyer FB, Shaw EG, O’Neill BP, Giannini C, Brown PD. Intracranial low-grade gliomas in adults: 30-year experience with long-term follow-up at Mayo Clinic. Neuro Oncol. 2009;11(4):437–45. Epub 20081118. doi: 10.1215/15228517-2008-102. PubMed PMID: 19018039; PMCID: PMC2743224.

17. Stummer W, Pichlmeier U, Meinel T, Wiestler OD, Zanella F, Reulen HJ, Group AL-GS. Fluorescence-guided surgery with 5-aminolevulinic acid for resection of malignant glioma: a randomised controlled multicentre phase III trial. Lancet Oncol. 2006;7(5):392–401. doi: 10.1016/S1470-2045(06)70665-9. PubMed PMID: 16648043.

18. Stummer W, Reulen HJ, Meinel T, Pichlmeier U, Schumacher W, Tonn JC, Rohde V, Oppel F, Turowski B, Woiciechowsky C, Franz K, Pietsch T, Group AL-GS. Extent of resection and survival in glioblastoma multiforme: identification of and adjustment for bias. Neurosurgery. 2008;62(3):564–76; discussion –76. doi: 10.1227/01.neu.0000317304.31579.17. PubMed PMID: 18425006.

19. Valdes PA, Jacobs V, Harris BT, Wilson BC, Leblond F, Paulsen KD, Roberts DW. Quantitative fluorescence using 5-aminolevulinic acid-induced protoporphyrin IX biomarker as a surgical adjunct in low-grade glioma surgery. J Neurosurg. 2015;123(3):771–80. Epub 20150703. doi: 10.3171/2014.12.JNS14391. PubMed PMID: 26140489; PMCID: PMC4646619.

20. Valdes PA, Leblond F, Kim A, Harris BT, Wilson BC, Fan X, Tosteson TD, Hartov A, Ji S, Erkmen K, Simmons NE, Paulsen KD, Roberts DW. Quantitative fluorescence in intracranial tumor: implications for ALA-induced PpIX as an intraoperative biomarker. J Neurosurg. 2011;115(1):11–7. Epub 20110325. doi: 10.3171/2011.2.JNS101451. PubMed PMID: 21438658; PMCID: PMC3129387.

21. Folaron M, Strawbridge R, Samkoe KS, Serafini CE, Roberts DW, Davis SC. Elucidating the kinetics of sodium fluorescein for fluorescence-guided surgery of glioma. J Neurosurg. 2019;131(3):724–34. Epub 20180907. doi: 10.3171/2018.4.JNS172644. PubMed PMID: 30192200; PMCID: PMC6995036.

22. Hernot S, van Manen L, Debie P, Mieog JSD, Vahrmeijer AL. Latest developments in molecular tracers for fluorescence image-guided cancer surgery. Lancet Oncol. 2019;20(7):e354–e67. doi: 10.1016/S1470-2045(19)30317-1. PubMed PMID: 31267970.

23. Yan H, Parsons DW, Jin G, McLendon R, Rasheed BA, Yuan W, Kos I, Batinic-Haberle I, Jones S, Riggins GJ, Friedman H, Friedman A, Reardon D, Herndon J, Kinzler KW, Velculescu VE, Vogelstein B, Bigner DD. IDH1 and IDH2 mutations in gliomas. N Engl J Med. 2009;360(8):765–73. doi: 10.1056/NEJMoa0808710. PubMed PMID: 19228619; PMCID: PMC2820383.

24. Mardis ER, Ding L, Dooling DJ, Larson DE, McLellan MD, Chen K, Koboldt DC, Fulton RS, Delehaunty KD, McGrath SD, Fulton LA, Locke DP, Magrini VJ, Abbott RM, Vickery TL, Reed JS, Robinson JS, Wylie T, Smith SM, Carmichael L, Eldred JM, Harris CC, Walker J, Peck JB, Du F, Dukes AF, Sanderson GE, Brummett AM, Clark E, McMichael JF, Meyer RJ, Schindler JK, Pohl CS, Wallis JW, Shi X, Lin L, Schmidt H, Tang Y, Haipek C, Wiechert ME, Ivy JV, Kalicki J, Elliott G, Ries RE, Payton JE, Westervelt P, Tomasson MH, Watson MA, Baty J, Heath S, Shannon WD, Nagarajan R, Link DC, Walter MJ, Graubert TA, DiPersio JF, Wilson RK, Ley TJ. Recurring mutations found by sequencing an acute myeloid leukemia genome. N Engl J Med. 2009;361(11):1058–66. Epub 20090805. doi: 10.1056/NEJMoa0903840. PubMed PMID: 19657110; PMCID: PMC3201812.

25. Barbato MI, Barone AK, Aungst SL, Miller CP, Ananthula S, Bi Y, Yang Y, Li X, Xiong Y, Fan J, Dorff SE, Zhao H, Zhou H, Pradhan S, Scepura B, Sinha AK, Stephenson M, Bhatnagar V, Saber H, Rahman NA, Tang S, Pazdur R, Kluetz PG, Larkins E, Drezner N. FDA Approval Summary: Vorasidenib for IDH-Mutant Grade 2 Astrocytoma or Oligodendroglioma Following Surgery. Clin Cancer Res. 2025;31(21):4412–8. doi: 10.1158/1078-0432.CCR-25-1333. PubMed PMID: 40911439; PMCID: PMC12416742.

26. Brooks NA, Skwarska A, Salama V, Bender MH, Kays L, DeWalt RI, Perria B, Thete D, Manro JR, Cavitt R, Leon R, Gomez S, Torres R, Strelow JM, Milligan P, Newell K, Roth KD, Sarry JE, Chan SM, Lagutan DM, Romero R, Antonysamy S, Johnson RL, Gong X, Bauer RA, Burkholder TP, Hahn PJ, Rankovic Z, Boulet SL, DiNardo CD, Konopleva M, Gilmour R. LY3410738, a Covalent Inhibitor of Mutant IDH1/2, Is Effective in Acute Myeloid Leukemia Preclinical Models. Blood Cancer Discov. 2026;7(5):774–95. doi: 10.1158/2643-3230.BCD-25-0379. PubMed PMID: 42490065.

27. Harding JJ, Oh DY, Mercade TM, Goyal L, Varkaris A, Palmieri LJ, Ikeda M, Kondo S, Bai LY, Ueno M, Chen LT, Papadopoulos KP, Shroff RT, Kizilbash SH, Hollebecque A, Adeva J, Cosman R, Yokota T, Park JO, Turk A, Liao CY, Satoh T, Borad MJ, El-Khoueiry A, Azad N, Jaeckle KA, Loong HH, Yong WP, Bender MH, Varughese SC, Sachdeva D, Radtke DB, Gueorguieva I, Szpurka AM, Chen HR, Liu H, Xu X, Rodon J. Final Results from a First-in-Human Phase I Study of the Dual Isocitrate Dehydrogenase (IDH) 1/2 Inhibitor, LY3410738, in Advanced Solid Tumors Harboring IDH1 or IDH2 Mutations. Clin Cancer Res. 2025;31(23):4920–32. doi: 10.1158/1078-0432.CCR-25-0174. PubMed PMID: 41026608.

28. Wang LG, Montano AR, Combs JR, McMahon NP, Solanki A, Gomes MM, Tao K, Bisson WH, Szafran DA, Samkoe KS, Tichauer KM, Gibbs SL. OregonFluor enables quantitative intracellular paired agent imaging to assess drug target availability in live cells and tissues. Nat Chem. 2023;15(5):729–39. Epub 20230330. doi: 10.1038/s41557-023-01173-6. PubMed PMID: 36997700; PMCID: PMC10965356.

29. Malankar GS, Szafran DA, Kumar G, Pace J, Devereux M, Tao K, Gomes M, Greer WS, Rounds CC, Masillati AM, Gergis S, Ledvina H, Milnes KJ, Wong MH, Niedre MJ, Gibbs SL, Wang LG. Engineering NIR Probes to Enhance Affinity and Clinical Workflow Compatibility for Prostate Cancer Imaging. Angewandte Chemie International Edition. 2026;65(31):e20355. doi: 10.1002/anie.202520355.

30. McMahon NP, Solanki A, Wang LG, Montano AR, Jones JA, Samkoe KS, Tichauer KM, Gibbs SL. In situ single-cell therapeutic response imaging facilitated by the TRIPODD fluorescence imaging platform. Theranostics. 2024;14(7):2816–34. Epub 20240429. doi: 10.7150/thno.93256. PubMed PMID: 38773974; PMCID: PMC11103495.

