## Supplemental Information for "Molecularly targeted fluorescent probes for IDH1-mutant glioma imaging"

[§]To whom all correspondence should be addressed:
Summer L. Gibbs, Ph.D.
Oregon Health & Science University
Robertson Life Sciences Building
2730 S Moody Ave, Mail Code: CL3SG
Portland, OR 97201
Email: gibbss@ohsu.edu
Phone: 503-494-8940



**Synthetic Details**
**Figure S1**: LC-MS characterization of intermediate **2**.
**Figure S2**: $^1H$ NMR and LC-MS characterization of intermediate **3**.
**Figure S3**: LC-MS characterization of intermediate **4**.
**Figure S4**: $^1H$ NMR and HPLC characterization of **Crel-OF550(2)**.
**Figure S5**: $^1H$ NMR and LC-MS characterization of intermediate **5**.
**Figure S6**: LC-MS characterization of intermediate **6**.
**Figure S7**: $^1H$ NMR and HPLC characterization of **Crel-OF550(3)**.
**Figure S8**: Protein characterization and labeling of IDH1 WT and IDH1 Mutant R132H.
**Figure S9:** Cell line IDH mutation validation status using antibody staining.
**Figure S10:** Representative images of Crel-OF550(3) biodistribution following systemic administration.

### Synthetic Details:

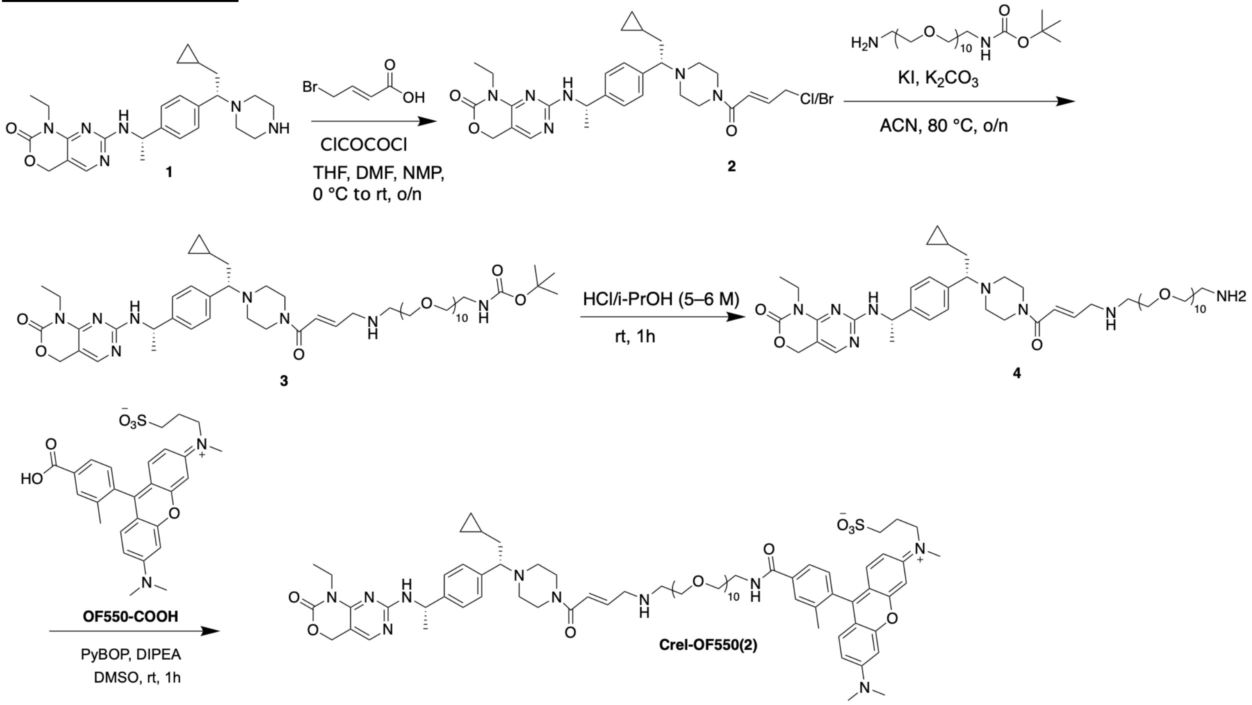


**7-(((*S*)-1-(4-((*S*)-1-(4-((*E*)-4-chloro/bromobut-2-enoyl)piperazin-1-yl)-2-cyclopropylethyl)phenyl)ethyl)amino)-1-ethyl-1,4-dihydro-2*H*-pyrimido[4,5-*d*][1,3]oxazin-2-one (2):** To a stirred solution of 4-bromobut-2-enoic acid (220 mg, 1.33 mmol) in anhydrous THF (1 mL) under a nitrogen atmosphere was added oxalyl chloride (1.11 mmol) dropwise at 0 °C. A catalytic amount of DMF (1 drop) was then added, and the reaction mixture was allowed to warm to room temperature and stirred for 2 h to generate the corresponding acid chloride. In a separate oven-dried flask, commercially available precursor **1** (200 mg, 0.44 mmol) was dissolved in anhydrous NMP under a nitrogen atmosphere and cooled to 0 °C. The freshly prepared acid chloride solution was added dropwise to the precursor solution at 0 °C. After the addition was complete, the reaction mixture was allowed to warm to room temperature and stirred overnight. Upon completion of the reaction (as monitored by TLC and LC-MS), the reaction mixture was concentrated under reduced pressure, and the resulting residue was purified by flash column chromatography on silica gel using $CH_2Cl_2$/MeOH as the eluent to afford the desired product **2** as a yellow oil (204 mg, 83% yield, calculated for the chloride). LC-MS showed that the product was mainly the allylic chloride, $[M+H]^+$ found 553.2, calcd for $C_{29}H_{38}ClN_6O_3$ 553.3. A minor signal at m/z 597/599 matched the corresponding bromide, which probably formed through bromide-to-chloride exchange during acid chloride formation. Both halides are displaced in the next step, so the material was not purified further and was used as obtained.

**tert-butyl ((E)-37-(4-((S)-2-cyclopropyl-1-(4-((S)-1-((1-ethyl-2-oxo-1,4-dihydro-2*H*-pyrimido[4,5-d][1,3]oxazin-7-yl)amino)ethyl)phenyl)ethyl)piperazin-1-yl)-37-oxo-3,6,9,12,15,18,21,24,27,30-decaoxa-33-azaheptatriacont-35-en-1-yl)carbamate (3):** Compound **2** (200 mg, 0.36 mmol) was dissolved in anhydrous acetonitrile (20 mL) under a nitrogen atmosphere. tert-Butyl (32-amino-3,6,9,12,15,18,21,24,27,30-decaoxadotriacontyl)carbamate (326 mg, 0.54 mmol) was added, followed by potassium iodide (KI, 60 mg, 0.36 mmol) and potassium carbonate ($K_2CO_3$, 150 mg, 1.09 mmol). The reaction mixture was stirred at 80 °C overnight. Upon completion of the reaction (as monitored by TLC), the reaction mixture was concentrated under reduced pressure. The crude residue was purified by preparative reverse-phase HPLC on a C18 column using a $CH_3CN/H_2O$ mobile phase to afford the desired product **3** (255 mg, 63% yield). $^1H$ NMR (400 MHz, DMSO-$d_6$) δ 8.39 (s, 1H), 8.06 (s, 1H), 7.50-7.45 (m, 4H), 6.78-6.74 (m, 2H), 6.62-6.55 (m, 1H), 5.16-5.08 (m, 2H), 5.04-4.88 (m, 2H), 4.42-4.38 (m, 3H), 4.15-3.92 (m, 2H), 3.77-3.73 (m, 3H), 3.67-3.64 (m, 2H), 3.59-3.47 (m, 38H), 3.38-3.32 (m, 3H), 3.11-3.03 (m, 6H), 2.75-2.66 (m, 2H), 2.41-2.33 (m, 1H), 1.68-1.62 (m, 1H), 1.47-1.45 (m, 3H), 1.36 (s, 9H), 0.91-0.76 (m, 2H), 0.28-0.26 (m, 2H), 0.13-0.08 (m, 2H). LC-MS(ESI) m/z $[M+H]^+$ found 1117.6, calcd for $C_{56}H_{93}N_8O_{15}$ 1117.7.

**7-(((S)-1-(4-((S)-1-(4-((E)-1-amino-3,6,9,12,15,18,21,24,27,30-decaoxa-33-azaheptatriacont-35-en-37-oyl)piperazin-1-yl)-2-cyclopropylethyl)phenyl)ethyl)amino)-1-ethyl-1,4-dihydro-2H-pyrimido[4,5-d][1,3]oxazin-2-one (4):** Compound **3** (200 mg, 0.18 mmol) was dissolved in HCl/i-PrOH (5–6 M) and stirred at room temperature for 1 h. The reaction progress was monitored by LC-MS. Upon completion, the solvent was removed under reduced pressure, and the resulting crude residue was used directly in the subsequent step without further purification. LC-MS(ESI) m/z $[M+H]^+$ found 1017.6, calcd for $C_{51}H_{85}N_8O_{13}$ 1017.6.

**(*E*)-3-((9-(4-carboxy-2-methylphenyl)-6-(dimethylamino)-3*H*-xanthen-3-ylidene)(methyl)ammonio)propane-1-sulfonate OF550-COOH:** Intermediate **OF550-COOH** was synthesized according to a previously published protocol.[28]

**3-(((*E*)-9-(4-(((*E*)-37-(4-((*S*)-2-cyclopropyl-1-(4-((*S*)-1-((1-ethyl-2-oxo-1,4-dihydro-2*H*-pyrimido[4,5-*d*][1,3]oxazin-7-yl)amino)ethyl)phenyl)ethyl)piperazin-1-yl)-37-oxo-3,6,9,12,15,18,21,24,27,30-decaoxa-33-azaheptatriacont-35-en-1-yl)carbamoyl)-2-methylphenyl)-6-(dimethylamino)-3*H*-xanthen-3-ylidene)(methyl)ammonio)propane-1-sulfonate (Crel-OF550(2)):** Under nitrogen atmosphere, a 1-dram glass vial was charged with compound **OF550-COOH** (10.0 mg, 19.66 µmol), compound **4** (40.8 mg, 39.32 µmol), and PyBOP (15.3 mg, 29.5 µmol). The vial was purged with nitrogen for an additional 15 min before the addition of anhydrous DMSO (0.5 mL), followed by N,N-diisopropylethylamine (DIPEA, 10.3 µL, 59 µmol). The reaction mixture was protected from light and stirred at room temperature for 1 h. Upon completion of the reaction (as monitored by LC–MS), the crude reaction mixture was purified by preparative reverse-phase HPLC on a C18 column using a MeCN/$H_2O$ gradient containing 0.1% (v/v) formic acid to afford the title compound as a red solid (9.6 mg, 31% yield). $^1H$ NMR (400 MHz, $CD_3OD$) δ 7.99-7.90 (m, 3H), 7.53-47(m, 4H), 7.53-47 (dd, *J*=7.9, 2.4, 1H), 7.22-7.10 (m, 5H), 7.03 (d, *J*=2.4, 1H), 6.83-6.71 (m, 2H), 5.14-5.07 (m, 3H), 4.37-4.35 (m, 2H), 3.92-3.77 (m, 9H), 3.73-3.57 (m, 41H), 3.34-3.33 (m, 8H), 3.30-3.27 (m, 2H), 2.91-2.88 (m, 3H), 2.49-2.45 (m, 1H), 2.21-2.12 (m, 5H), 2.04-2.03 (m, 1H), 1.75-1.71 (m, 1H), 1.53-1.52 (m, 3H), 1.33-1.29 (m, 4H), 0.92-0.89 (m, 3H), 0.35-0.29 (m, 3H), 0.17-0.14 (m, 1H), 0.07-0.04 (m, 1H). LC-MS(ESI) m/z $[M+2H]^{2+}$ found 754.7, calcd for $C_{78}H_{112}N_{10}O_{18}S$ 754.4.

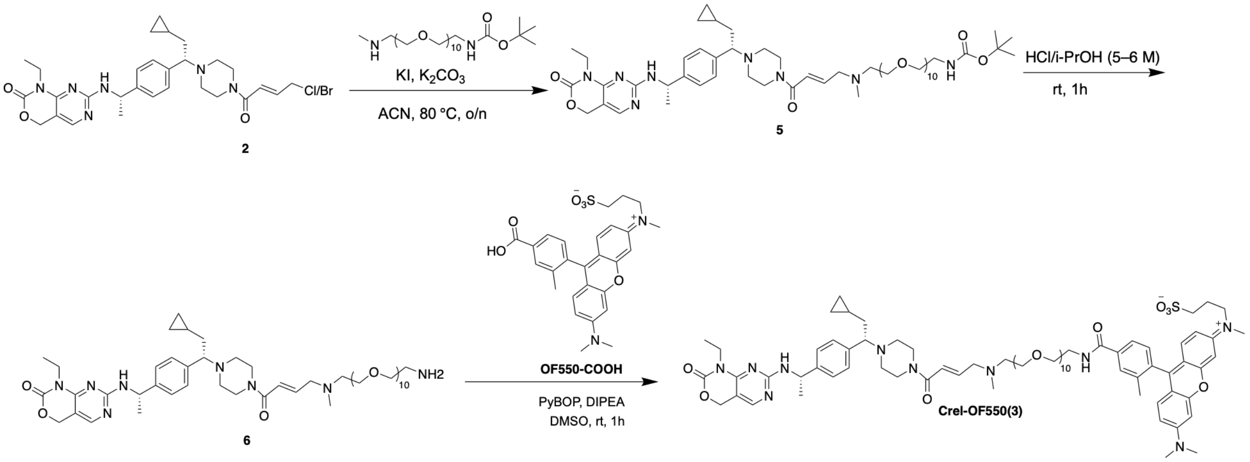


**tert-butyl ((E)-37-(4-((S)-2-cyclopropyl-1-(4-((S)-1-((1-ethyl-2-oxo-1,4-dihydro-2*H*-pyrimido[4,5-d][1,3]oxazin-7-yl)amino)ethyl)phenyl)ethyl)piperazin-1-yl)-33-methyl-37-oxo-3,6,9,12,15,18,21,24,27,30-decaoxa-33-azaheptatriacont-35-en-1-yl)carbamate (5):** Compound **2** (200 mg, 0.36 mmol) was dissolved in anhydrous acetonitrile (20 mL) under a nitrogen atmosphere. *tert*-butyl (5,8,11,14,17,20,23,26,29,32-decaoxa-2-azatetratriacontan-34-yl)carbamate (333 mg, 0.54 mmol) was added, followed by potassium iodide (KI, 60 mg, 0.36 mmol) and potassium carbonate ($K_2CO_3$, 150 mg, 1.09 mmol). The reaction mixture was stirred at 80 °C overnight. Upon completion of the reaction (as monitored by TLC), the reaction mixture was concentrated under reduced pressure. The crude residue was purified by preparative reverse-phase HPLC on a C18 column using a $CH_3CN$/$H_2O$ mobile phase to afford the desired product **5** (280 mg, 68% yield). $^1H$ NMR (400 MHz, DMSO-$d_6$) δ 8.50 (s, 1H), 8.16-8.03 (m, 1H), 7.55-7.47 (m, 4H), 6.86-6.75 (m, 2H), 6.67-6.65 (m, 1H), 5.14-5.07 (m, 2H), 4.98-4.94 (m, 1H), 4.39-4.32 (m, 2H), 3.75-3.73 (m, 3H), 3.58-3.54 (m, 5H), 3.50-3.47 (m, 38H), 3.38-3.33 (m, 3H), 3.05 (q, *J*=6.0, 3H), 2.79-2.75 (m, 4H), 2.59-2.56 (m, 1H), 2.41-2.33 (m, 1H), 1.68-1.63 (m, 1H), 1.50-1.44 (m, 3H), 1.38 (s, 3H), 1.36 (s, 9H), 0.83-0.76 (m, 2H), 0.27-0.25 (m, 2H), 0.13-0.07 (m,2H). LC-MS(ESI) m/z $[M+H]^+$ found 1131.6, calcd for $C_{57}H_{95}N_8O_{15}$ 1131.7.

**7-(((*S*)-1-(4-((*S*)-1-(4-((*E*)-1-amino-33-methyl-3,6,9,12,15,18,21,24,27,30-decaoxa-33-azaheptatriacont-35-en-37-oyl)piperazin-1-yl)-2-cyclopropylethyl)phenyl)ethyl)amino)-1-ethyl-1,4-dihydro-2*H*-pyrimido[4,5-*d*][1,3]oxazin-2-one (6):** Compound **5** (200 mg, 0.18 mmol) was dissolved in HCl/i-PrOH (5–6 M) and stirred at room temperature for 1 h. The reaction progress was monitored by LC-MS. Upon completion, the solvent was removed under reduced pressure, and the resulting crude residue was used directly in the subsequent step without further purification. LC-MS(ESI) m/z $[M+H]^+$ found 1031.6, calcd for $C_{52}H_{87}N_8O_{13}$ 1031.7.

**3-(((*E*)-9-(4-(((*E*)-37-(4-((*S*)-2-cyclopropyl-1-(4-((*S*)-1-((1-ethyl-2-oxo-1,4-dihydro-2*H*-pyrimido[4,5-*d*][1,3]oxazin-7-yl)amino)ethyl)phenyl)ethyl)piperazin-1-yl)-33-methyl-37-oxo-3,6,9,12,15,18,21,24,27,30-decaoxa-33-azaheptatriacont-35-en-1-yl)carbamoyl)-2-methylphenyl)-6-(dimethylamino)-3*H*-xanthen-3-ylidene)(methyl)ammonio)propane-1-sulfonate (Crel-OF550(3)):** Under nitrogen atmosphere, a 1-dram glass vial was charged with compound **OF550-COOH** (10.0 mg, 19.66 µmol), compound **6** (40.6 mg, 39.32 µmol), and PyBOP (15.3 mg, 29.5 µmol). The vial was purged with nitrogen for an additional 15 min before the addition of anhydrous DMSO (0.5 mL), followed by N,N-diisopropylethylamine (DIPEA, 10.3 µL, 59 µmol). The reaction mixture was protected from light and stirred at room temperature for 1 h. Upon completion of the reaction (as monitored by LC–MS), the crude reaction mixture was purified by preparative reverse-phase HPLC on a C18 column using a MeCN/$H_2O$ gradient containing 0.1% (v/v) formic acid to afford the title compound as a red solid (10.2 mg, 34% yield). $^1H$ NMR (400 MHz, $CD_3OD$-$d_4$) δ 8.01-7.98 (m, 2H), 7.93-7.91 (m, 1H), 7.58-7.53 (m, 4H), 7.39 (dd, *J*=8.0, 1.4, 1H), 7.20-7.09 (m, 5H), 7.03 (d, *J*=2.4, 1H), 6.92-6.88 (m, 1H), 6.79-6.72 (m, 1H), 5.17-5.15 (m, 3H), 4.46-4.43 (m, 1H), 4.06-3.82 (m, 10H), 3.73-3.57 (m, 41H), 3.49-3.39 (m, 2H), 3.34-3.33 (m, 8H), 3.16-3.09 (m, 3H), 2.92-2.88 (m, 6H), 2.53-2.46 (m, 1H), 2.21-1.94 (m, 6H), 1.78-1.71 (m, 1H), 1.63-1.58 (m, 3H), 1.33-1.29 (m, 1H), 0.98-0.89 (m, 3H), 0.35-0.33 (m, 2H), 0.28-0.27 (m, 1H), 0.20-0.16 (m, 1H), 0.10-0.05 (m, 1H). LC-MS(ESI) m/z $[M+2H]^{2+}$ found 761.4, calcd for $C_{79}H_{114}N_{10}O_{18}S$ 761.4.

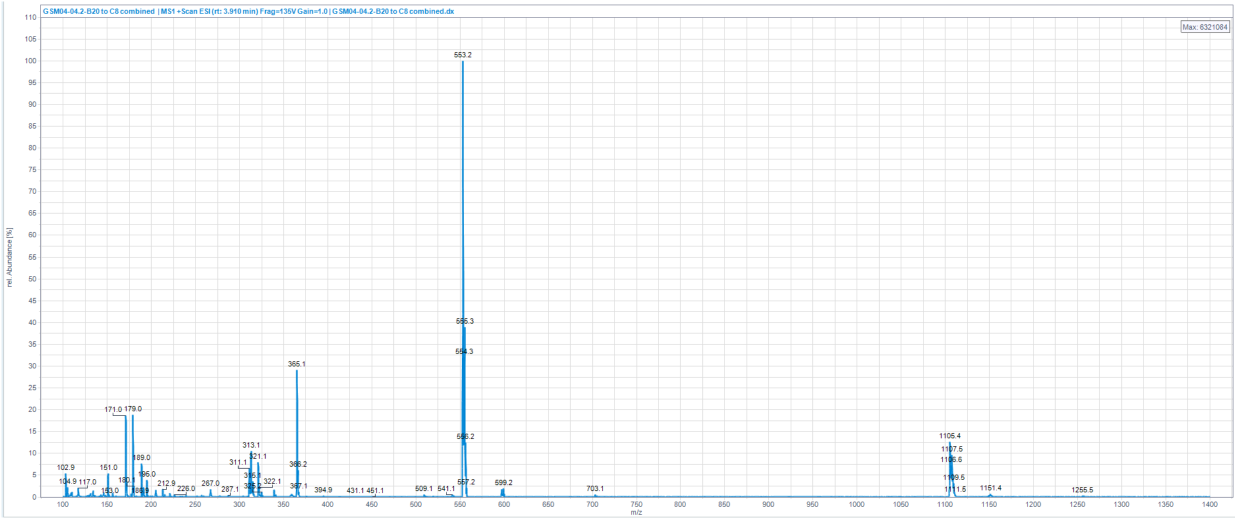


**Figure S1**: LC-MS characterization of intermediate **2**.

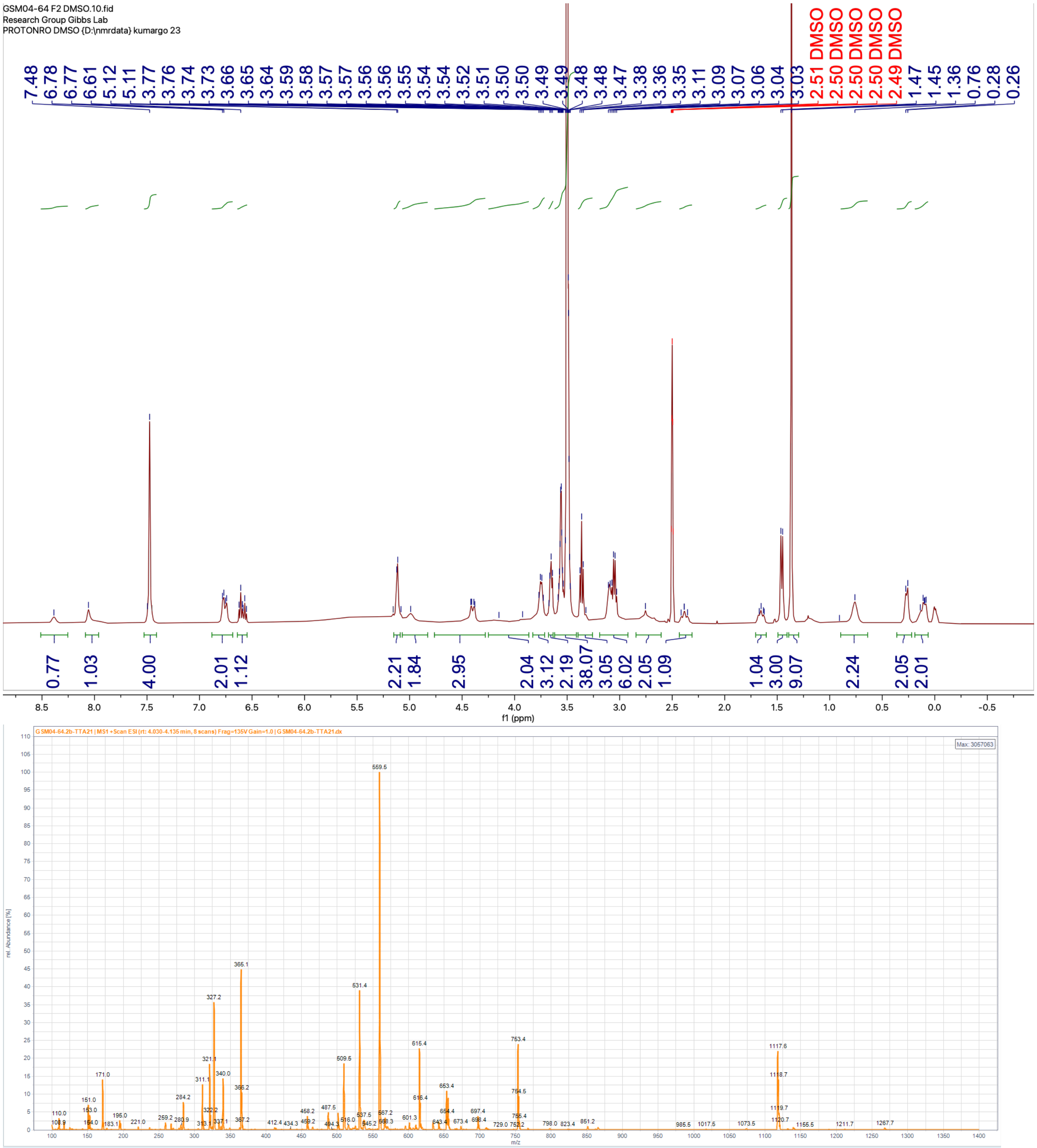


**Figure S2**: $^1H$ NMR and LC-MS characterization of intermediate **3**.

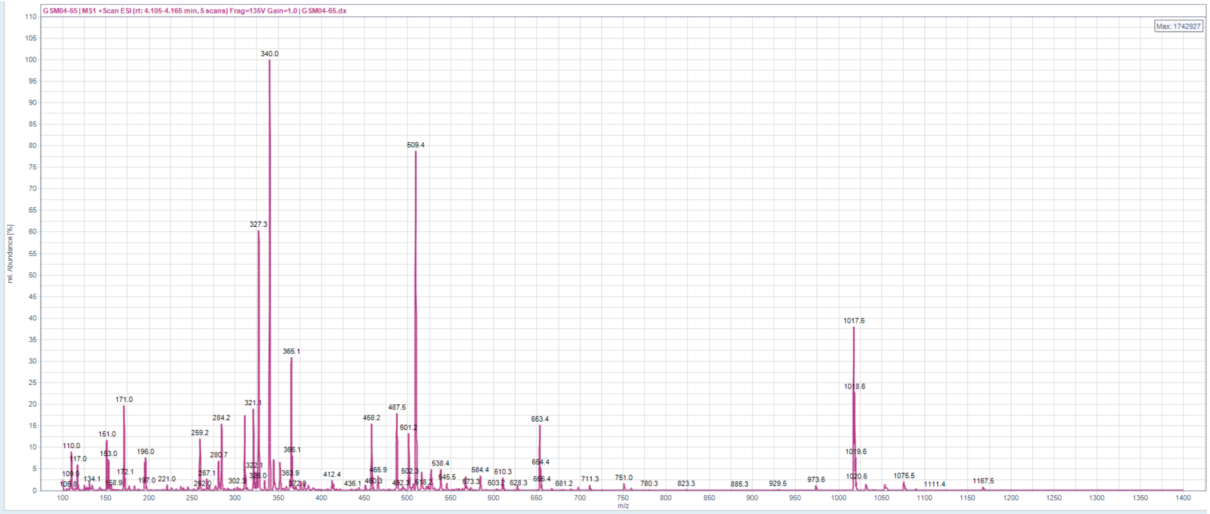


**Figure S3**: LC-MS characterization of intermediate **4**.

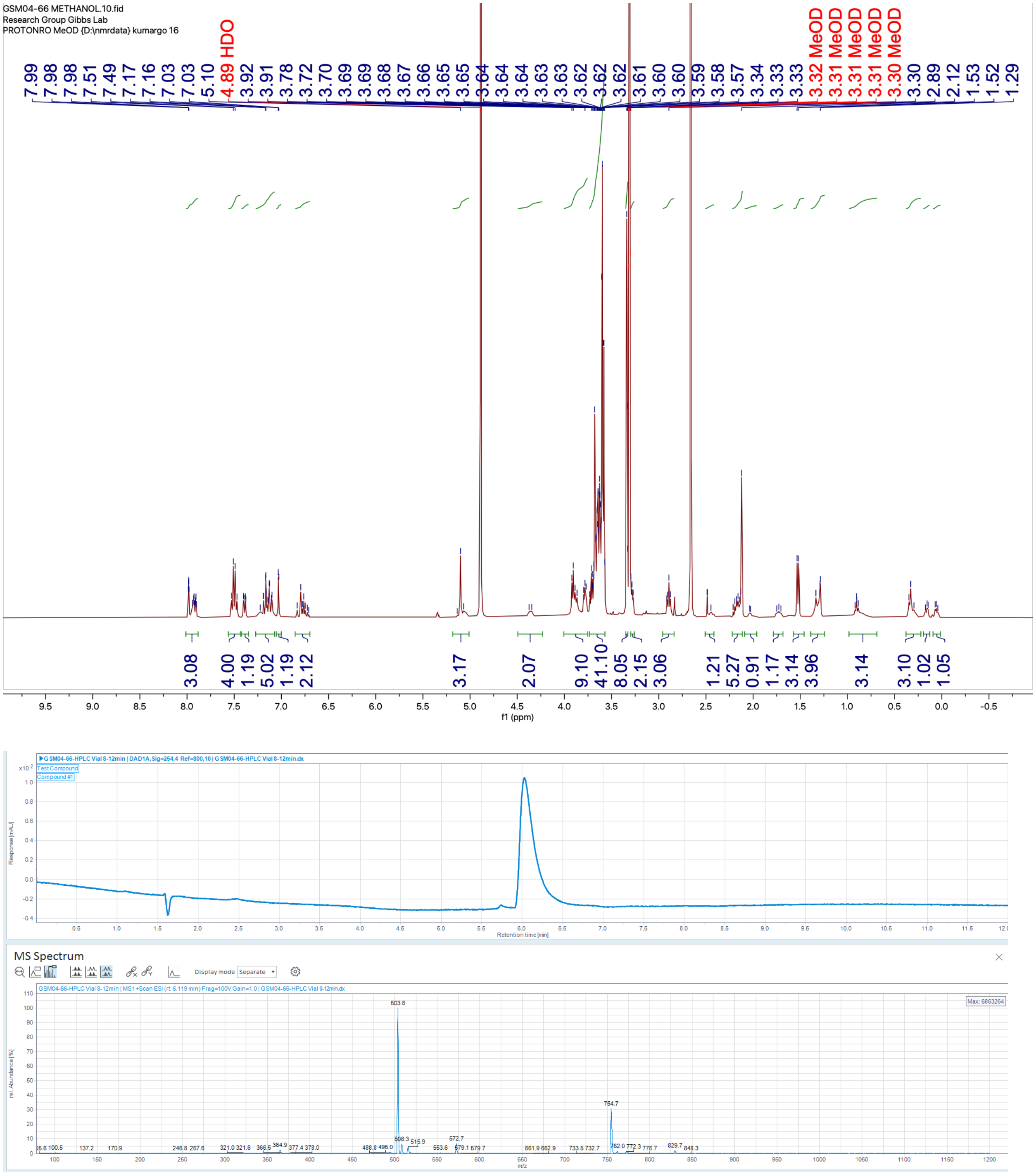


**Figure S4**: $^1$H NMR and HPLC characterization of **CreI-OF550(2)**.

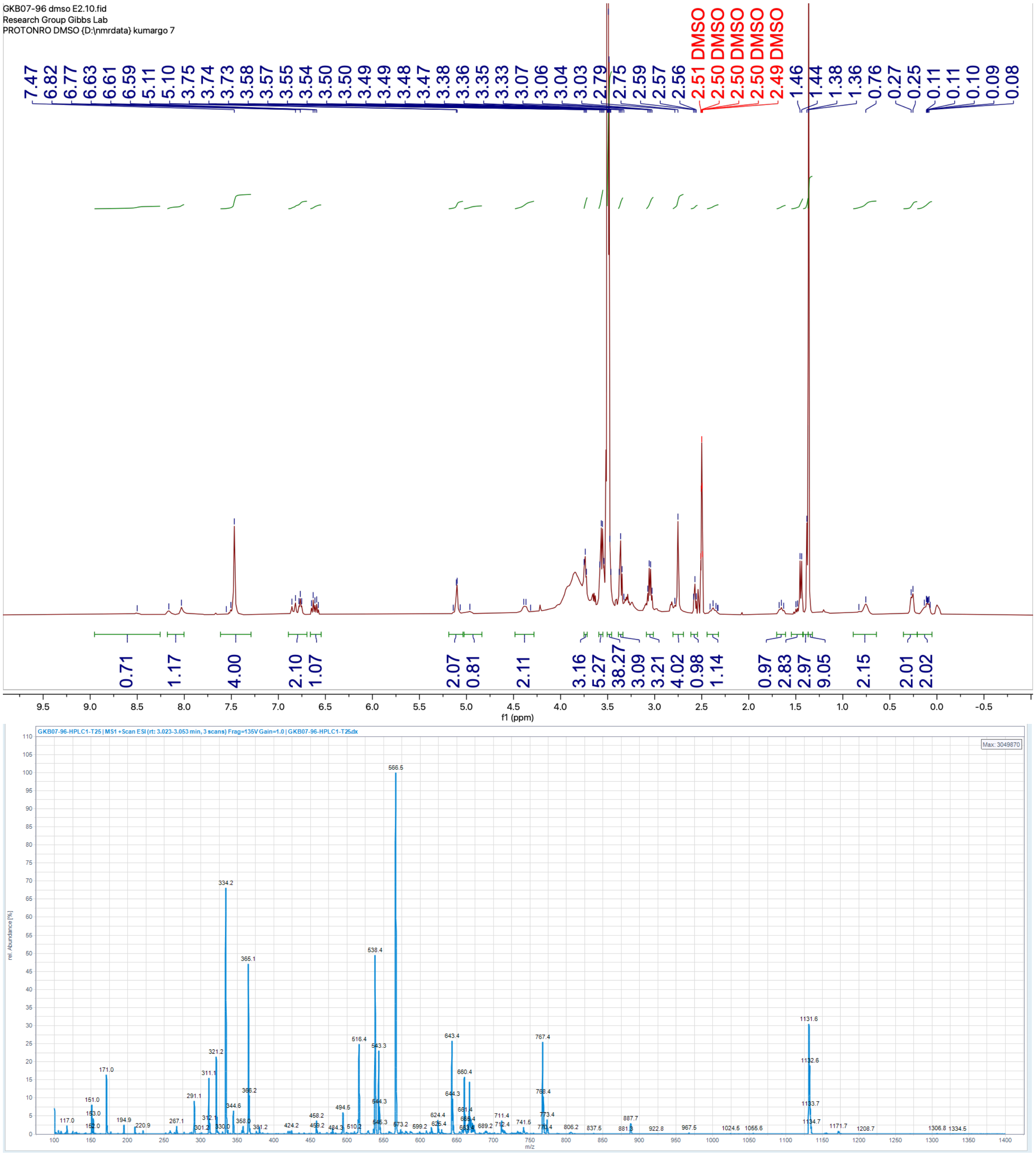


**Figure S5**: $^1H$ NMR and LC-MS characterization of intermediate **5**.

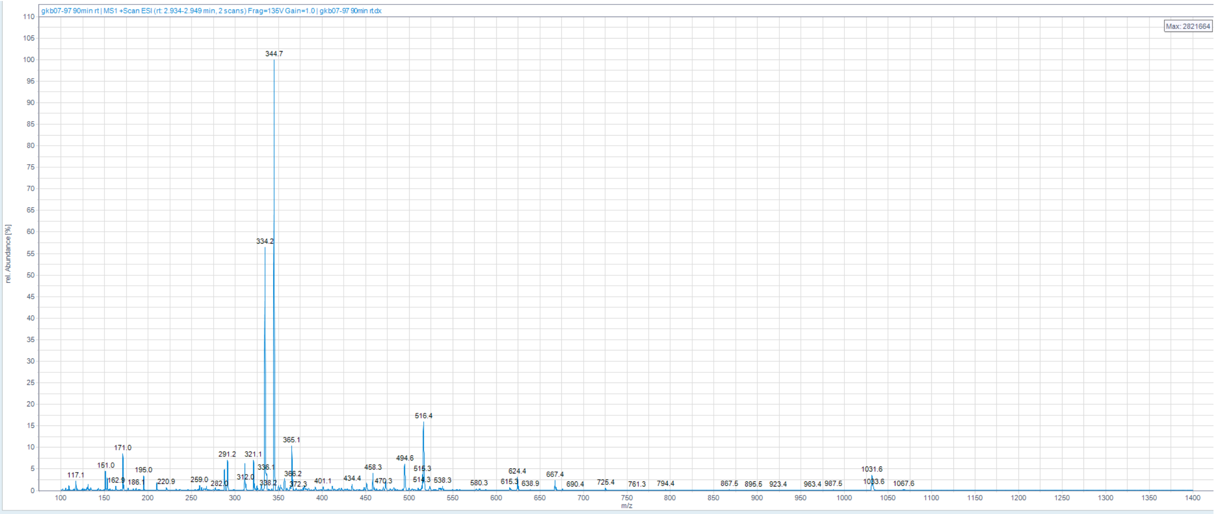


**Figure S6**: LC-MS characterization of intermediate **6**.

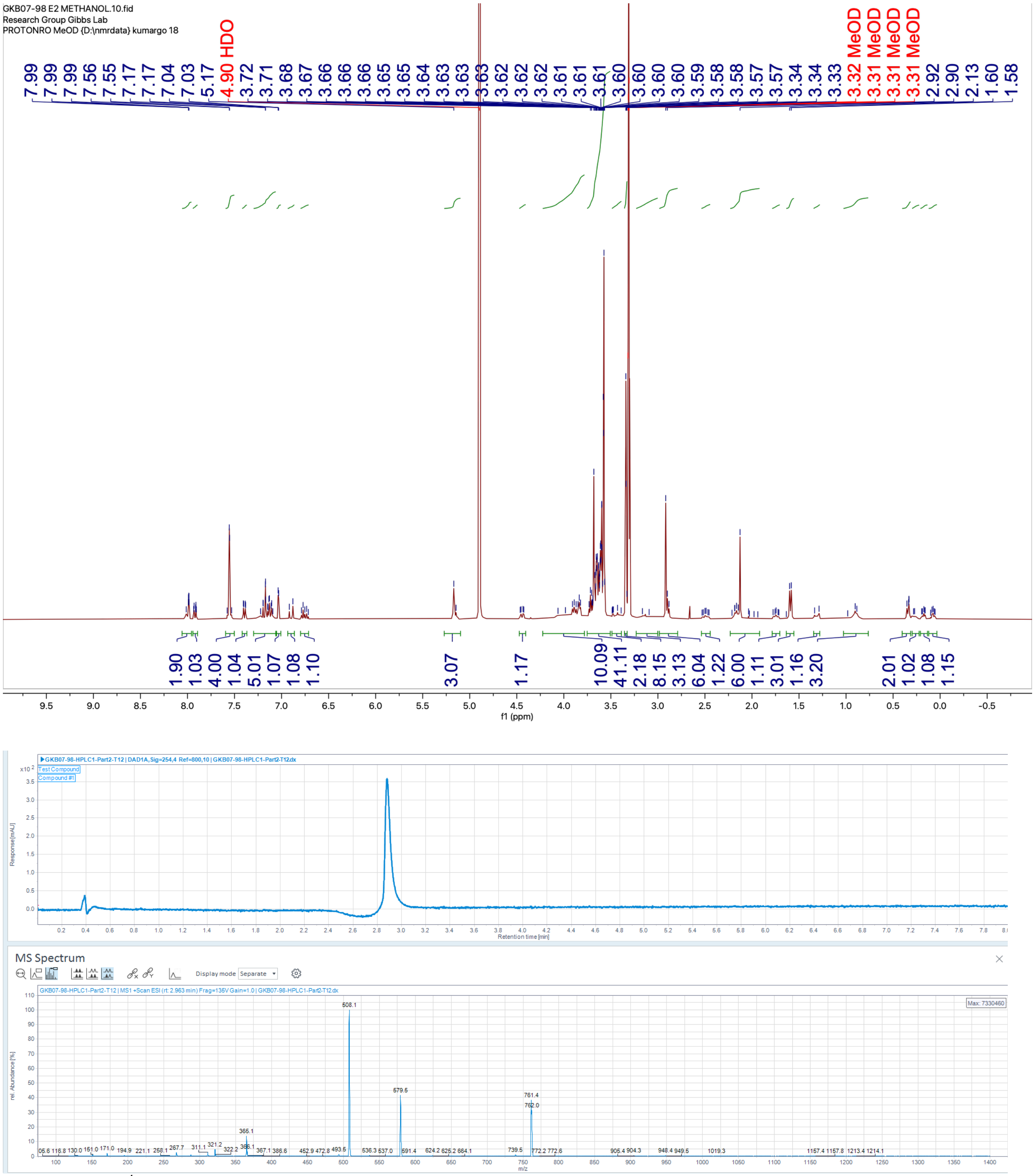



**Figure S7**: $^1H$ NMR and HPLC characterization of **Crel-OF550(3)**.

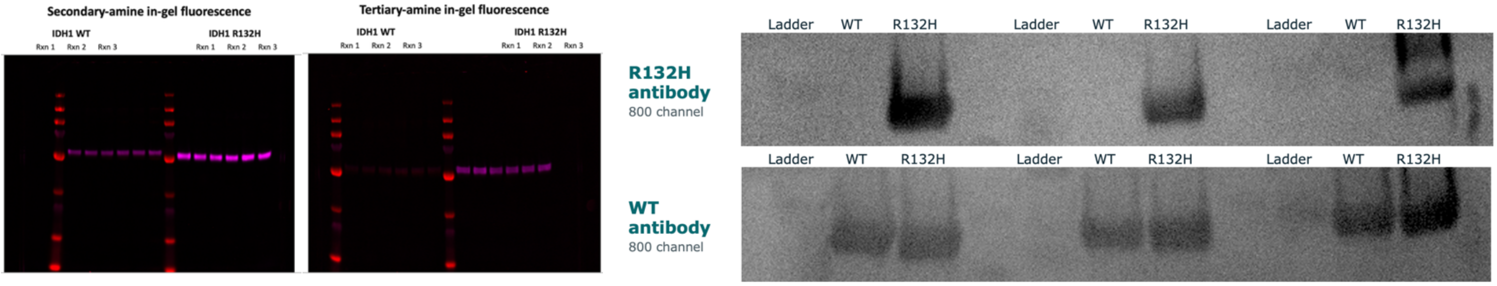



**Figure S8**: Protein characterization and labeling of IDH1 WT and IDH1 Mutant R132H.

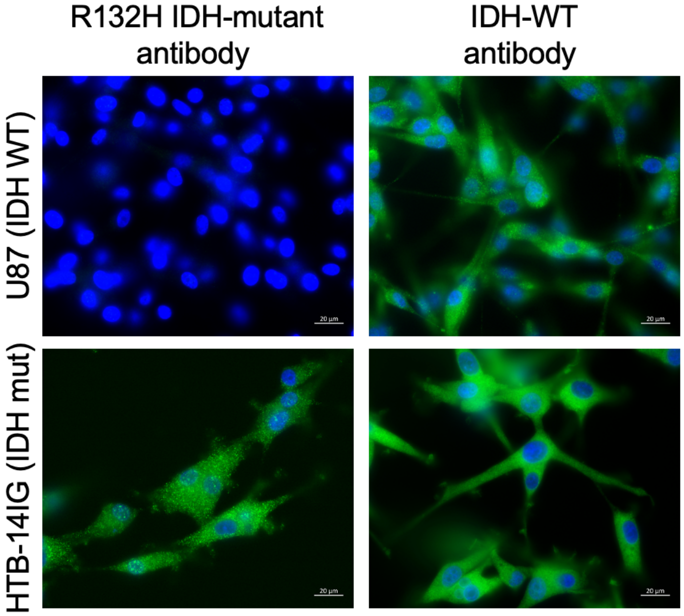


**Figure S9:** Validation of IDH-mutation status on U87 (IDH WT) and HTB-14IG (IDH mutant) cell lines using fixed-cell antibody staining.

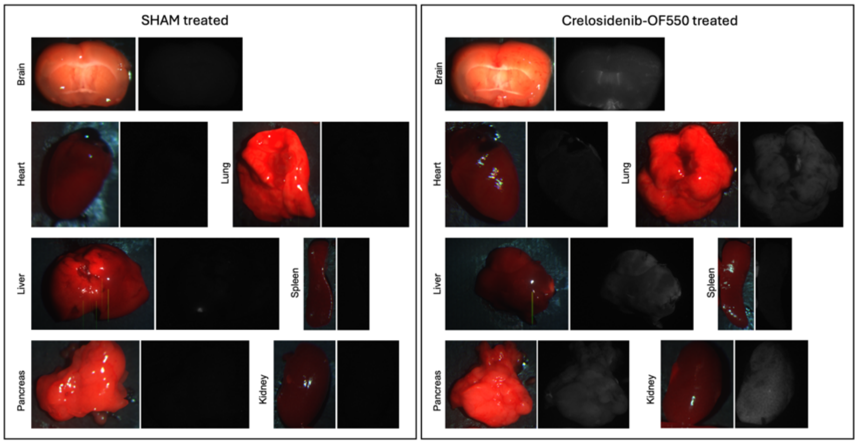


**Figure S10:** Representative white light and matched fluorescence images of Crel-OF550(3) biodistribution following systemic administration compared to vehicle injected control animals.
